# Astrocytic remodeling and sex-dependent glutamatergic adaptations in the prefrontal cortex and nucleus accumbens in a preclinical model of persistent inflammatory pain

**DOI:** 10.64898/2026.12.07.771994

**Authors:** Paula Andrés-Herrera, María De Jorge, Ana Polache, Javier Cuitavi, Lucía Hipólito

## Abstract

Astrocytes contribute to the regulation of glutamate homeostasis and neuronal function, but their involvement in supraspinal mechanisms underlying persistent inflammatory pain remains poorly understood. Here, we investigated astrocytic reactivity, glutamatergic signaling, and cognitive performance in male and female rats seven days after complete Freund’s adjuvant (CFA) injection. Persistent inflammatory pain increased glial fibrillary acidic protein immunoreactivity throughout the prefrontal cortex (PFC) and the number of S100B-positive cells in the prelimbic and infralimbic cortices. Although the expression and colocalization of complement component 3 with S100B remained unchanged, CFA treatment reduced S100A10 expression and its colocalization with S100B across all PFC subregions, suggesting a selective remodeling of astrocytic molecular profiles. Despite these astrocytic alterations, the expression of the major glutamate transporters GLT-1 and GLAST, the cystine/glutamate antiporter xCT, and PFC glutamate levels remained largely unaffected by inflammatory pain. In contrast, neuronal glutamatergic signaling showed region- and sex-dependent adaptations. CFA treatment reduced NR2A subunit expression in the PFC and induced differential changes in NR2A and NR2B expression in the nucleus accumbens (NAc), with reduced NR2A in females and increased NR2B in males. Finally, inflammatory pain did not affect recognition memory but was associated with a lack of above-chance spatial memory performance in the Barnes maze. Together, these findings reveal that persistent inflammatory pain induces selective astrocytic remodeling and sex-dependent glutamatergic adaptations across the PFC–NAc circuit, highlighting potential links between glial responses, neuronal plasticity, and cognitive alterations.

**HIGHLIGHTS:**

- Persistent inflammatory pain increases astrocytic reactivity in the prefrontal cortex.
- Astrocytic S100A10-associated features are selectively reduced in CFA-treated rats, despite preserved glutamate homeostasis in the prefrontal cortex.
- Persistent inflammatory pain induces sex-dependent NMDAR remodeling across the PFC to NAc circuit.

## 1. Introduction

Astrocytes play a key role in maintaining glutamate homeostasis within the central nervous system (CNS). They regulate extracellular glutamate levels through excitatory amino acid transporters (EAATs), mainly glutamate-aspartate transporter (EAAT1/GLAST) and glutamate transporter-1 (EAAT2/GLT-1), which contributes to more than 90 % of the glutamate uptake in the CNS (Sakai *et al.,* 2025). Consequently, impairment of astrocytic glutamate uptake disrupts glutamate homeostasis, leading to neuronal hyperexcitability, excitotoxicity, and synaptic dysfunction (Domínguez-González *et al.,* 2024). In addition to astrocytic regulation of glutamate availability, glutamatergic neurotransmission also depends on the activation and composition of N-methyl-D-aspartate receptors (NMDAR), which influence receptor kinetics, calcium signaling, and downstream pathways involved in synaptic plasticity and cortical function (Paoletti *et al.,* 2013).

After noxious stimulation, astrocytes undergo a series of molecular, morphological, metabolic, and functional changes collectively known as reactive astrogliosis. This process is triggered by the activation of intracellular signaling pathways and is accompanied by profound transcriptional remodeling (Li *et al*., 2019; Escartin *et al*., 2021). Reactive astrocytes release pro-inflammatory cytokines and other mediators, including chemokines or gliotransmitters, which can modulate synaptic transmission, impair neuronal plasticity, and promote the persistence of central nociceptive activity (Kuner & Flor, 2016; Ji *et al.,* 2019; Nasir *et al.,*2025). Other reactive states include neuroprotective and homeostatic profiles, which are associated with neuronal support and tissue repair. Importantly, these states are not mutually exclusive, astrocytes may exhibit overlapping molecular and functional features from different profiles (Santiago-Balsameda *et al.,* 2024). Therefore, reactive astrogliosis is currently considered a dynamic adaptive response that can either preserve or disrupt CNS homeostasis depending on the pathological context (Escartin *et al.,* 2021).

Increasing evidence suggests that astrocyte-mediated mechanisms underly the maintenance of chronic pain (McKenzie *et al*., 2025; Nasir *et al.,* 2025). Chronic pain affects an estimated 20% of the world’s population and is consistently recognized as a major global health problem (Rikard *et al.,* 2023, Dueñas *et al.,* 2024). It is characterized by profound neuroplastic changes within the CNS that make it more sensitive to stimuli, leading to allodynia and hyperalgesia (Lu and Gao, 2022). Among the mechanisms contributing to these changes, neuroinflammation has emerged as a key driver of pain becoming chronic. In patients with chronic pain, glial cells in spinal cord and brain release proinflammatory cytokines and chemokines, which promote neuroinflammation and contribute to the development of central sensitization (Taylor *et al*., 2015; Cuitavi *et al.,* 2023; Li *et al*., 2025).

Astrocyte reactivity has been extensively studied in the spinal cord, although supraspinal astrocytes also contribute to the development and maintenance of chronic pain (Ji *et al*., 2019; Tang *et al.,* 2021). Among supraspinal regions, the prefrontal cortex (PFC) is critical in the emotional and cognitive dimensions of pain and undergoes functional and structural alterations during pain becoming chronic (Ong *et al.,* 2018; Kummer *et al.,* 2024). Dysfunction of the PFC has been associated with the chronicity of pain, particularly through alterations in glutamatergic corticostriatal projections to the nucleus accumbens (NAc). Under physiological conditions, this circuit exerts an important modulatory influence on nociceptive processing, and its optogenetic activation not only produces analgesic and antinociceptive effects in rodent models but also attenuates the affective responses associated with pain (Ong *et al.,* 2019; Zhou *et al.,* 2018). In contrast, maladaptive plasticity within this pathway has been proposed to contribute to the transition from acute to chronic pain (Löffler *et al.,* 2022). In agreement with this hypothesis, some studies have provided evidence that stronger functional connectivity between the PFC and the NAc are an indirect marker of pain persistence (Baliki *et al.,* 2012; Park *et al.,* 2022).

Despite their relevance to chronic pain, the role of astrocytes remains poorly characterized, especially in supraspinal regions. Although neuroinflammation has been associated with astrocyte activation and changes in the expression of genes involved in synaptic plasticity (Díaz-Castro *et al*., 2021), it is still unknown how these astrocytic alterations affect glutamate homeostasis, neuronal function, and the cognitive impairments frequently associated with chronic pain. Thereby, we hypothesize that inflammatory pain induces functional alterations in PFC astrocytes that disrupt glutamate homeostasis, leading to impaired neuronal plasticity and altered cortical function. In the present study, we investigate the impact of persistent inflammatory pain on astrocyte reactivity, glutamate transporters, and glutamate receptor expression in the PFC. Additionally, we also explore possible cognitive dysfunction associated with persistent inflammatory pain.

## 2. Methods

### 2.1. Animals

The study comprised 116 Sprague Dawley rats (58 of each sex; Envigo, Barcelona, Spain), distributed among four independent cohorts. Cohort 1 comprised 32 rats (8 per experimental group) and provided samples for immunofluorescence following mechanical sensitivity testing with Von Frey filaments. A separate cohort of 32 rats (8 per group) was allocated to Western blotting. Cohort 3 (32 rats; 8 per group) was used for Novel Object Recognition (NOR), Hargreaves testing and paw thickness measurements, with magnetic resonance spectroscopy (MRS) additionally performed in a subset (6 per group). Spatial memory in the Barnes Maze and paw thickness were assessed in cohort 4 (20 rats; 5 per group).

Rats were maintained at the University of Valencia animal facility under a reversed 12h light/12h dark schedule (lights on at 20:00), with ambient temperature and humidity set at 23 ± 1°C and 60%, respectively. Enriched standard plastic cages measuring 42 × 27 × 18 cm were used, and the animals had unrestricted access to food and tap water. The University of Valencia Animal Welfare Ethics Committee approved the experimental protocols, which complied with EEC Council Directive 63/2010 and Spanish legislation (RD 53/2013).

### 2.2. Inflammatory pain model and nociception assessment

Persistent inflammatory pain was induced in 29 males and 29 females by administering 0.1 mL of complete Freund’s adjuvant (CFA) subcutaneously into the plantar surface of the hind paw. The CFA preparation was emulsified in sterile saline at a 1:2 dilution. Control rats (32 males and 33 females) were injected with sterile saline (Lorente *et al*., 2022; Cuitavi *et al*., 2023).

Nociceptive sensitivity was evaluated at baseline and on day 7 following saline or CFA administration. Mechanical thresholds were determined in 8 rats per group using the simplified up–down procedure reported by Lorente *et al*. (2022). Each rat was given 20 min to habituate to the testing room and behavioral chambers before five Von Frey filaments (Aesthesio, San José, CA) were applied manually. Thermal thresholds were assessed using the Hargreaves test.

For thermal sensitivity measurements (8 rats per group), each animal acclimated in an individual transparent plastic chamber. A movable heat source was positioned beneath the plantar aspect of the hind paw, and paw withdrawal latency was measured at an infrared intensity setting of 52. Five readings were obtained from the injected paw, separated by 5 min; the extreme values (minimum and maximum) were excluded (Cheah *et al*., 2017; Martínez *et al*., 2017). Peripheral inflammation was evaluated at the experimental endpoint by measuring paw thickness in 52 rats (13 per group).

### 2.3. Immunofluorescence

On day 7 following SAL or CFA administration, 32 rats (16 of each sex) received an overdose of pentobarbital. Transcardial perfusion was carried out using 200 mL PBS followed by 300 mL of 4% paraformaldehyde prepared in 0.1 M PB. Following removal, the brains were kept in the same fixative at 4°C for a further 24 h and subsequently immersed in 30% sucrose until they sank. A freezing microtome (Leica, Nussloch, Germany) was used to cut coronal sections at a thickness of 40 μm.

#### 2.3.1. GFAP and S100B staining

GFAP and S100B immunofluorescence was conducted in 32 rats (8 saline-treated and 8 CFA-treated animals of each sex), following the procedure of Lorente *et al*. (2022). Sections were first blocked for 60 min at room temperature (RT) in TBS-Tx (0.3%) containing 30% normal donkey serum (Thermo Fisher). Primary antibody labeling proceeded overnight at 4°C in 0.03% TBS-Tx supplemented with 20 µL/mL normal donkey serum. The corresponding secondary antibodies were applied in the primary antibody diluent for 120 min at RT. Each incubation was followed by three 5-min rinses in TBS. Sections were mounted on slides using VECTASHIELD Antifade Mounting Medium with DAPI (Vector Laboratories, Burlingame, CA). Table 1 specifies the antibodies and working dilutions.

**Table 1.**
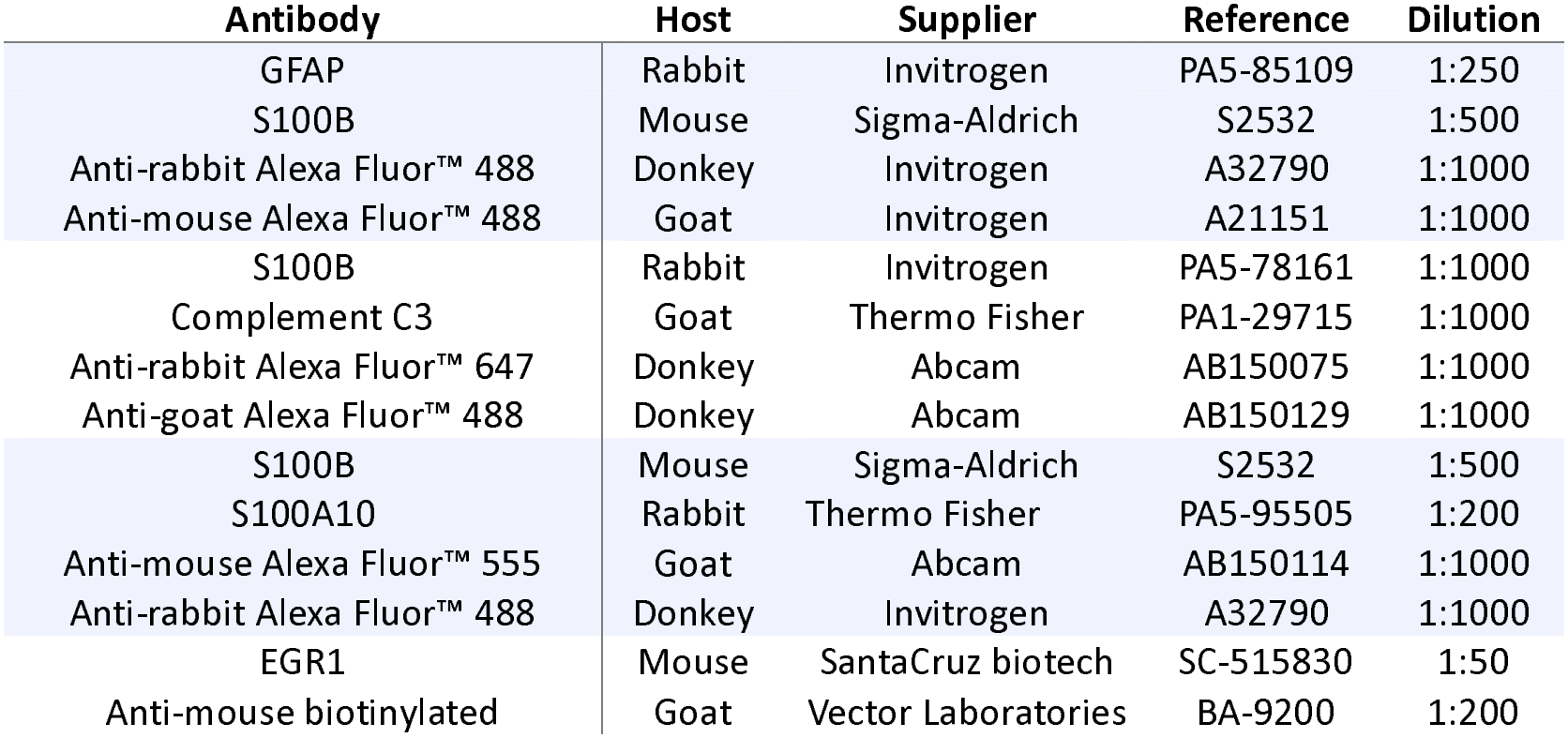
List of antibodies used for immunostaining.

| **Antibody** | **Host** | **Supplier** | **Reference** | **Dilution** |
|---|---|---|---|---|
| GFAP | Rabbit | Invitrogen | PA5-85109 | 1:250 |
| S100B | Mouse | Sigma-Aldrich | S2532 | 1:500 |
| Anti-rabbit Alexa Fluor™ 488 | Donkey | Invitrogen | A32790 | 1:1000 |
| Anti-mouse Alexa Fluor™ 488 | Goat | Invitrogen | A21151 | 1:1000 |
| S100B | Rabbit | Invitrogen | PA5-78161 | 1:1000 |
| Complement C3 | Goat | Thermo Fisher | PA1-29715 | 1:1000 |
| Anti-rabbit Alexa Fluor™ 647 | Donkey | Abcam | AB150075 | 1:1000 |
| Anti-goat Alexa Fluor™ 488 | Donkey | Abcam | AB150129 | 1:1000 |
| S100B | Mouse | Sigma-Aldrich | S2532 | 1:500 |
| S100A10 | Rabbit | Thermo Fisher | PA5-95505 | 1:200 |
| Anti-mouse Alexa Fluor™ 555 | Goat | Abcam | AB150114 | 1:1000 |
| Anti-rabbit Alexa Fluor™ 488 | Donkey | Invitrogen | A32790 | 1:1000 |
| EGR1 | Mouse | SantaCruz biotech | SC-515830 | 1:50 |
| Anti-mouse biotinylated | Goat | Vector Laboratories | BA-9200 | 1:200 |

The cingulate (CgL), prelimbic (PrL) and infralimbic (IL) cortices were imaged through a 20× objective (Leica Biosystems, Germany), with a field of view of 441 × 330 µm. For glial fibrillary acidic protein (GFAP), mean gray intensity (MGI) was extracted from the images in FIJI. Cells immunopositive for S100 calcium-binding protein B (S100B) were enumerated manually.

#### 2.3.2. S100B/C3 and S100B/S100A10 staining

Double-label immunofluorescence was performed on sections from a subset of the rats that underwent Von Frey testing (6 control and 6 CFA-treated rats of each sex; 24 in total). Selected sections were transferred to TBS before blocking at RT for 90 min in TBS supplemented with normal donkey serum (10%; Thermo Fisher), bovine serum albumin (BSA; 1%; PanReac AppliChem), Triton X-100 (0.1%) and glycine (0.75%; Sigma). For the overnight primary antibody incubation at 4°C, the diluent consisted of TBS with normal goat serum (1%), BSA (0.1%), Triton X-100 (0.1%) and glycine (0.75%). Secondary antibody labeling was carried out in this diluent at RT for 120 min. Three washes of 5 min in TBS separated the incubation steps and were repeated after the final incubation. Sections were slide-mounted and coverslipped with DAPI-containing VECTASHIELD Antifade Mounting Medium (Vector Laboratories, Burlingame, CA). Antibody identities and dilutions are listed in Table 1.

Confocal imaging of the CgL, PrL and IL was performed at 20× magnification. A Leica SPE laser scanning confocal microscope (Leica Microsystems, Wetzlar, Germany) was used for the S100B/complement component 3 (C3) combination, and an Olympus FV1000 system (Olympus, Tokyo, Japan) for S100B/S100 calcium-binding protein A10 (S100A10). FIJI was used to extract MGI values for C3 and S100A10. The Colocalization Threshold plugin provided Pearson’s and Manders’ coefficients for the S100B–C3 and S100B–S100A10 signal pairs.

#### 2.3.3. EGR1 staining

EGR1 immunostaining was conducted in 8 rats per sex and treatment group (32 rats in total). Brain sections underwent a 25-min incubation in 4% paraformaldehyde at RT, followed by 30 min in TBS containing 1% hydrogen peroxide (H₂O₂). The blocking step used 30% normal goat serum (NGS; Thermo Fisher) in 0.3% TBS-Tx for 60 min at RT. Sections were exposed to the primary antibody at 4°C overnight in 0.03% TBS-Tx supplemented with 20 µL/mL NGS. The relevant biotinylated secondary antibody was diluted in the same buffer and applied for 120 min at RT. This was followed by a 30-min incubation with Vectastain Elite ABC Reagent (Vector Laboratories, BA-9200) at RT. Each incubation was followed by three TBS rinses lasting 5 min each. Chromogenic development in 3,3’-diaminobenzidine proceeded for 10 min and was terminated using TB. Sections were then processed through 96° ethanol, 100° ethanol and xylol, with two successive 5-min incubations at each step. Table 1 provides details of the primary and secondary antibodies and their dilutions.

Slides were coverslipped with EUKIT mounting medium (Sigma-Aldrich). Images for manual enumeration of EGR1-positive nuclei were obtained with an optical microscope (Leica Biosystems, Germany) using a 20× objective and a field size of 441 × 330 µm.

#### 2.4. Western blot

For Western blot analysis, 32 rats (8 control and 8 CFA-treated rats of each sex) were euthanized with an isoflurane overdose. The mPFC (4.20 to 3.00 mm) and NAc (2.52 to 0.96 mm) were dissected from freshly removed brains. Homogenization was performed with 0.5 mL of chilled extraction buffer per 250 mg of tissue. The buffer contained IGEPAL CA-630 (1%), Tris-HCl (20 mM, pH 8), NaCl (130 M), NaF (10 mM) and protease inhibitor cocktail (1%). Following 30 min of refrigeration, lysates were centrifuged for 15 min at 13,000 rpm and 4°C. Protein in the recovered supernatants was quantified by the Bradford method (Bio-Rad). For electrophoresis, 20 μg of protein per sample was applied to 1-mm-thick 8% acrylamide gels and separated at 120 V in a buffer containing glycine (14.41 g/L), Tris base (3.028 g/L) and sodium dodecyl sulfate (1 g/L). Transfer onto nitrocellulose membranes (Bio-Rad) was performed using a Trans-Blot Turbo™ semi-dry apparatus (Bio-Rad) at 25 V for 25 min. The transfer buffer comprised Trizma base (3 g/L), glycine (14.42 g/L) and methanol (20%).

Membranes were blocked for 60 min at RT using either 5% skimmed milk or 5% BSA in TBS-T (2.44 g/L Tris base, 8 g/L NaCl and 0.1% Tween 20). Primary antibody incubation was performed at 4°C overnight, with an additional 2 h at RT for NMDAR2A and NMDAR2B. The corresponding secondary antibodies were subsequently applied at RT for 60 min (Table 2). Three 5-min washes in TBS-T were included between incubation steps. After secondary antibody incubation, two further 5-min washes in TBS-T preceded a 20-min wash in TBS (2.44 g/L Tris base and 8 g/L NaCl). Where required, membranes were treated with Restore Western Blot Stripping Buffer (Thermo Scientific) before incubation with another primary antibody.

**Table 2.** List of antibodies used for western blot analysis.

| **Antibody** | **Host** | **Supplier** | **Reference** | **Dilution** |
|---|---|---|---|---|
| GLT-1 | Rabbit | Abcam | AB41621 | 1:1000 |
| xCT | Rabbit | Invitrogen | PA1-16893 | 1:1000 |
| GLAST | Rabbit | NovusBio | NB100-1869 | 1:1000 |
| mGluR2 | Mouse | EMD Millipore | MABN1189 | 1:500 |
| NMDAR1 | Rabbit | Sigma | 68913 | 1:1000 |
| NMDAR2A | Rabbit | EMD Millipore | AB1555P | 1:500 |
| NMDAR2B | Mouse | EMD Millipore | MAB5574 | 1:1000 |
| GAPDH | Rabbit | Sigma | 69545 | 1:500 |
| Anti-rabbit, HRP | Goat | Invitrogen | 31460 | 1:5000 |
| Anti-mouse, HRP | Goat | Invitrogen | 31430 | 1:1000 |

GAPDH served as the loading control. For each protein, band values were expressed relative to those of the male control group, which was assigned a value of 100%.

### 2.5. Magnetic resonance spectroscopy

Relative metabolite concentrations in the PFC were evaluated using proton magnetic resonance spectroscopy (¹H-MRS) on day 7 after saline or CFA injection. The sample comprised 23 rats: 12 females (6 per treatment) and 11 males (5 controls and 6 CFA-treated rats). Thermal nociception and peripheral inflammation were also evaluated in this cohort by Hargreaves testing and paw thickness measurements, respectively.

Spectroscopy was conducted on a Bruker BioSpec Maxwell MRI 70/17 scanner operating at 7 T (Bruker BioSpin, Ettlingen, Germany), with ParaVision 360.3.5 software. A 20-mm surface coil was used for signal acquisition under isoflurane anesthesia.

A semi-LASER (Semi-Localization by Adiabatic Selective Refocusing) sequence was used to collect single-voxel spectra within a 3 × 1.5 × 3 mm³ volume in the PFC. The echo time (TE) was 20.8 ms and the repetition time (TR) was 3000 ms. Acquisition of 256 averages took approximately 13 min for each animal.

Creatine (Cr) provided the within-animal reference for metabolite measurements. The integrated glutamate signal was divided by the Cr peak area to obtain the Glu/Cr ratio, limiting inter-animal variability and enabling comparisons across groups (Hall *et al*., 2012).

### 2.6. Behavioral procedures

#### 2.6.1. Novel Object Recognition test

The NOR paradigm was used to assess recognition memory in 32 rats (8 per sex and treatment group). Testing took place in a square 45 × 45 cm open-field arena. As described by Lorente *et al*. (2022), the objects were chosen for their neutral character: they had neither inherent biological significance nor a history of reinforcement for the rats.

Testing was organized into habituation, familiarization and recognition sessions. Five days after saline or CFA administration, rats were individually exposed to the unoccupied arena for 10 min. On day 6, two identical objects were introduced and each rat was released from the center, oriented away from the objects, for a 5-min exploration session. On day 7, a new object differing from the familiar one in shape and color was substituted for one of the two objects. The rat was then given another 5 min to explore.

Novel-object preference was quantified as a percentage (preference index, PI): 100 × exploration time of the novel object / combined exploration time of the familiar and novel objects.

Thermal nociception and peripheral inflammation in the NOR cohort were additionally evaluated using the Hargreaves test and paw thickness measurements, respectively.

#### 2.6.2. Barnes Maze test

Barnes Maze performance was examined in 20 rats (5 males and 5 females for each treatment). The maze comprised a circular black Plexiglas platform, 120 cm across and positioned 90 cm above the floor. Eighteen equally spaced peripheral openings (9 cm in diameter) were closed with removable black Plexiglas covers, except for the target opening, which led to a detachable black escape box. At the start of each trial, the animal was placed inside a cylindrical chamber in the middle of the platform. Following a short acclimation period to standardize its orientation, the chamber was raised to initiate exploration.

The abbreviated Barnes Maze procedure was based on Attar *et al*. (2013) and commenced on the third day after saline or CFA treatment. After one habituation session, rats completed five training trials over three successive days (one trial on the first day and two trials on each of the following two days). Successive trials were separated by at least 30 min. Spatial memory retention was evaluated in a probe trial 48 h after the last training session, on day 7 following injection.

Acquisition trials ended when the animal located the target hole or when the 3-min exploration limit was reached. Animals that found the hole entered the escape box, whereas those that did not were guided to it; in both cases, the rat remained inside for 60 s before being returned to its home cage. The latency to locate the target hole served as the principal spatial learning outcome. For the retention probe, a black Plexiglas insert sealed the target opening after removal of the escape box. Rats explored the platform for 120 s, during which occupancy time in the target zone (the former escape-hole location) was measured as an indicator of spatial memory.

Rats in the Barnes Maze cohort also underwent Hargreaves testing and paw thickness measurements to characterize thermal nociception and peripheral inflammation.

### 2.7. Statistics

Data are reported as mean ± standard error of the mean (SEM). The Shapiro–Wilk and Levene tests were used to evaluate normality and equality of variances, respectively, before selecting the statistical approach. Normally distributed data were analyzed by one-way ANOVA, two-way ANOVA or two-way repeated-measures ANOVA, as appropriate, with Bonferroni-adjusted post hoc comparisons. If variances were unequal, a generalized linear model specifying a normal distribution and an identity link was fitted with a robust covariance estimator to accommodate heteroscedasticity. Main and interaction effects were evaluated using Type III Wald chi-square statistics. The Kruskal–Wallis test was applied when normality could not be established. All analyses were conducted in IBM SPSS Statistics v24 at a confidence level of 95%.

## 3. Results

### 3.1. CFA induces mechanical and thermal hypersensitivity

The Von Frey test showed that mechanical nociceptive thresholds were lower in both male and female rats under persistent inflammatory pain 7 days after saline or CFA injection (Figure S1A). The ANOVA for repeated measures detected significant differences in pain (F(1,28)=61.421, p<0.001), time (F(1,28)=103.462 p<0.001) and time x pain (F(1,28)=116.783 p<0.001). Post-hoc analyses revealed that CFA-injected animals showed a significant lower mechanical threshold at 7 days after the injection compared to their own basal (p<0.001), which does not occur with the animals injected with saline.

The thermal sensitivity threshold was assessed by using the Hargreaves test. CFA-treated animals showed a significant decrease in the withdrawal latency (Figure S1B). The ANOVA for repeated measures detected significant differences in pain (F(1,28)=56.479, p<0.001), time (F(1,28)=73.741 p<0.001) and time x pain (F(1,28)=95.995 p<0.001). Post-hoc analyses revealed that CFA-injected animals showed a significant lower thermal threshold at 7 days after the injection compared to their own basal (p<0.001).

Additionally, paw thickness was measured at the experimental endpoint to assess inflammation. CFA-animals preserved the paw inflammation until the end of the experimental procedure latency (Figure S1C).

### 3.2. Persistent inflammatory pain induces astrocytic alterations in the PFC

#### 3.2.1. Inflammatory pain increases GFAP fluorescence intensity and S100B-positive cells in PFC

GFAP and S100B immunostaining were used to assess changes in astrocytic activation. Figure 1C shows that persistent inflammatory pain significantly increases GFAP MGI in the three subregions of the PFC (two-way ANOVA CgL: F(1,24)=7.051, p=0.014; PrL: F(1,24)=9.007, p=0.006; IL: F(1,24)=4.758, p=0.038). Moreover, inflammatory pain significantly increases the number of S100B-positive cells in both PrL and IL (Figure 1G, two-way ANOVA PrL: F(1,25)=14.195, p<0.001; IL: F(1,25)=17.647, p<0.001)). The post-hoc analysis indicates that CFA-treated females show a significant increase in S100B-positive cells in IL subregion compared to control females and CFA-males (p<0.001 and p=0.01 respectively).

**Figure 1.**
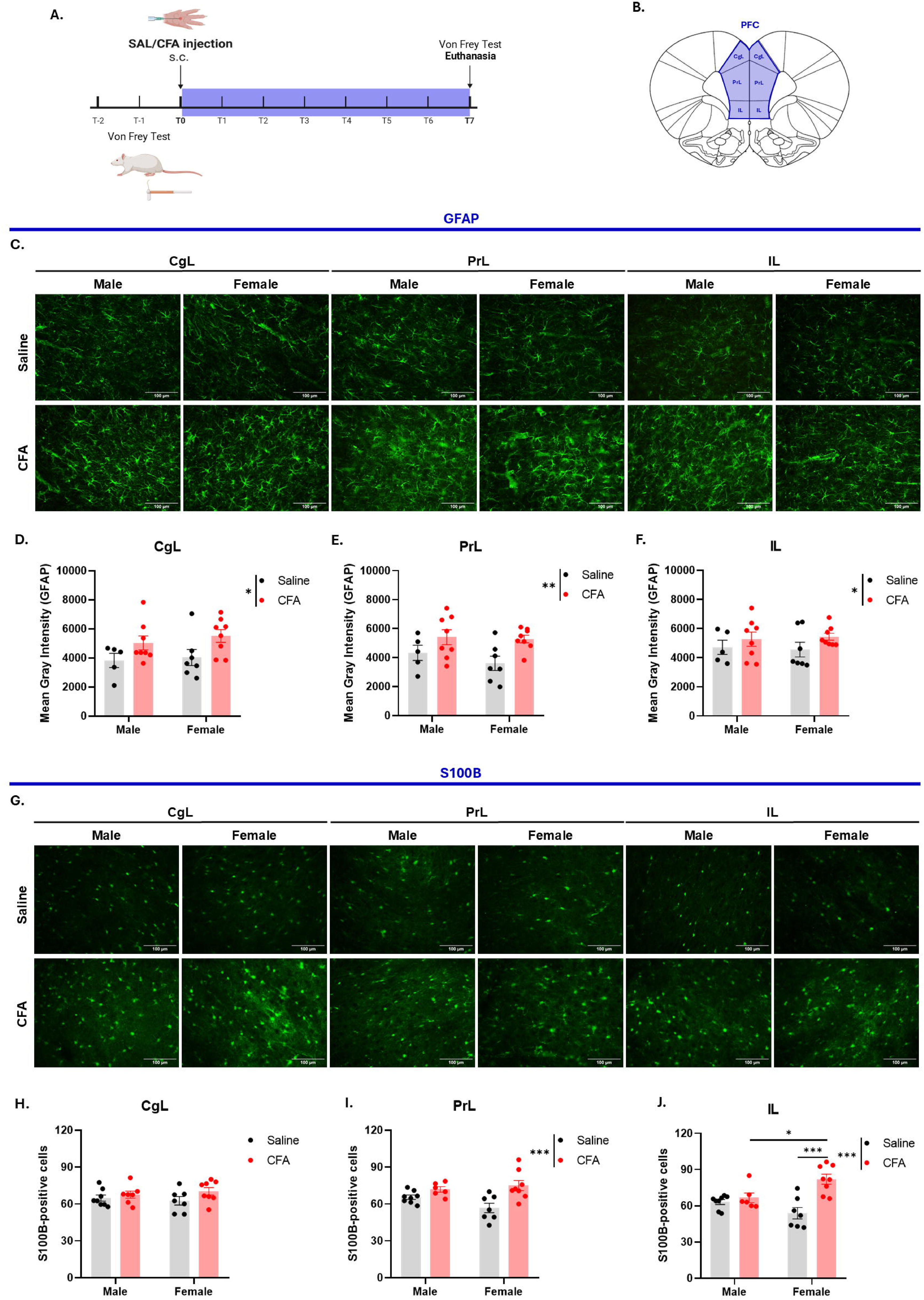
CFA-induced persistent inflammatory pain increases astrocytic markers in PFC. **A)** Schematic of the experimental design. **B)** Diagram of coronal section indicating the three subregions of PFC analysed: cingulate (CgL), prelimbic (PrL) and infralimbic (IL). **C)** Representative images of the alterations of GFAP in each PFC area 7 days after saline/CFA injection. Mean ± SEM of mean gray intensity of GFAP in CgL **(D)**, PrL **(E)** and IL **(F)** 7 days after saline/CFA injection (n=8/group). **G)** Representative images of the alterations of S100B in each PFC area 7 days after saline/CFA injection. Mean ± SEM of S100B-positive cells in CgL **(H)**, PrL **(I)** and IL **(J)** 7 days after saline/CFA injection (n=8/group). *p<0.05, **p<0.01, ***p<0.005 (two-way ANOVA followed by Bonferroni multiple comparisons). Grey bars represent animals injected with saline whereas red bars represent animals injected with CFA. Points represent the individual data from each animal within each group. CFA, complete Freund adjuvant; s.c., subcutaneous; PFC, prefrontal cortex; CgL, cingulate; PrL, prelimbic; IL, infralimbic; GFAP, glial fibrillar acidic protein; S100B, S100 calcium-binding protein B.

Values of the F and p for the main factors (pain and sex), and the interaction of those factors obtained from the two-way ANOVA analysis are summarized in Table S1.

#### 3.2.2. Inflammatory pain induces a selective remodeling of astrocytic state in PFC

Given the observed increase in astrocytic markers following persistent inflammatory pain, we next investigated whether these alterations were accompanied by changes in the expression of phenotype-associated astrocytic markers. We assessed the colocalization of S100B with C3, a marker associated with a pro-inflammatory astrocyte state, and S100A10, which has been associated with a reparative astrocyte state. Colocalization was quantified using Pearson’s correlation coefficient (PCC), while Manders’ overlap coefficients (M1 and M2) were calculated as complementary measures. The analysis was carried out on the three subregions conforming to the PFC: CgL, PrL and IL.

According to the statistical test (Table S1), no significant differences were observed in the PCC between S100B and C3 in saline- and CFA-treated animals in any of the subregions (Figure S2). Complementing these findings, C3 expression in the three subregions of the PFC was not altered by persistent inflammatory pain.

In contrast, CFA-induced inflammatory pain significantly reduced the PCC between S100B and S100A10 in CgL, PrL and IL subregions (Figure 2; Wald chi-square CgL: Wald χ²(1)=15,430 p<0,001; PrL: Wald χ²(1)=18,636 p<0,001; two-way ANOVA IL: F(1,20)=14.059, p=0.001). Consistent with these findings, S100A10 MGI across the three PFC subregions was also significantly decreased by inflammatory pain. Interestingly, S100A10 analysis revealed a significant main effect of sex, with female rats displaying higher fluorescence intensity than male across all the subregions, independently of inflammatory pain (Figure 2). Values of the F and p for the main factor (pain and sex), and the interaction of those factors obtained from the Wald chi-squared or two-way ANOVA analysis are summarized in Table S1.

**Figure 2.**
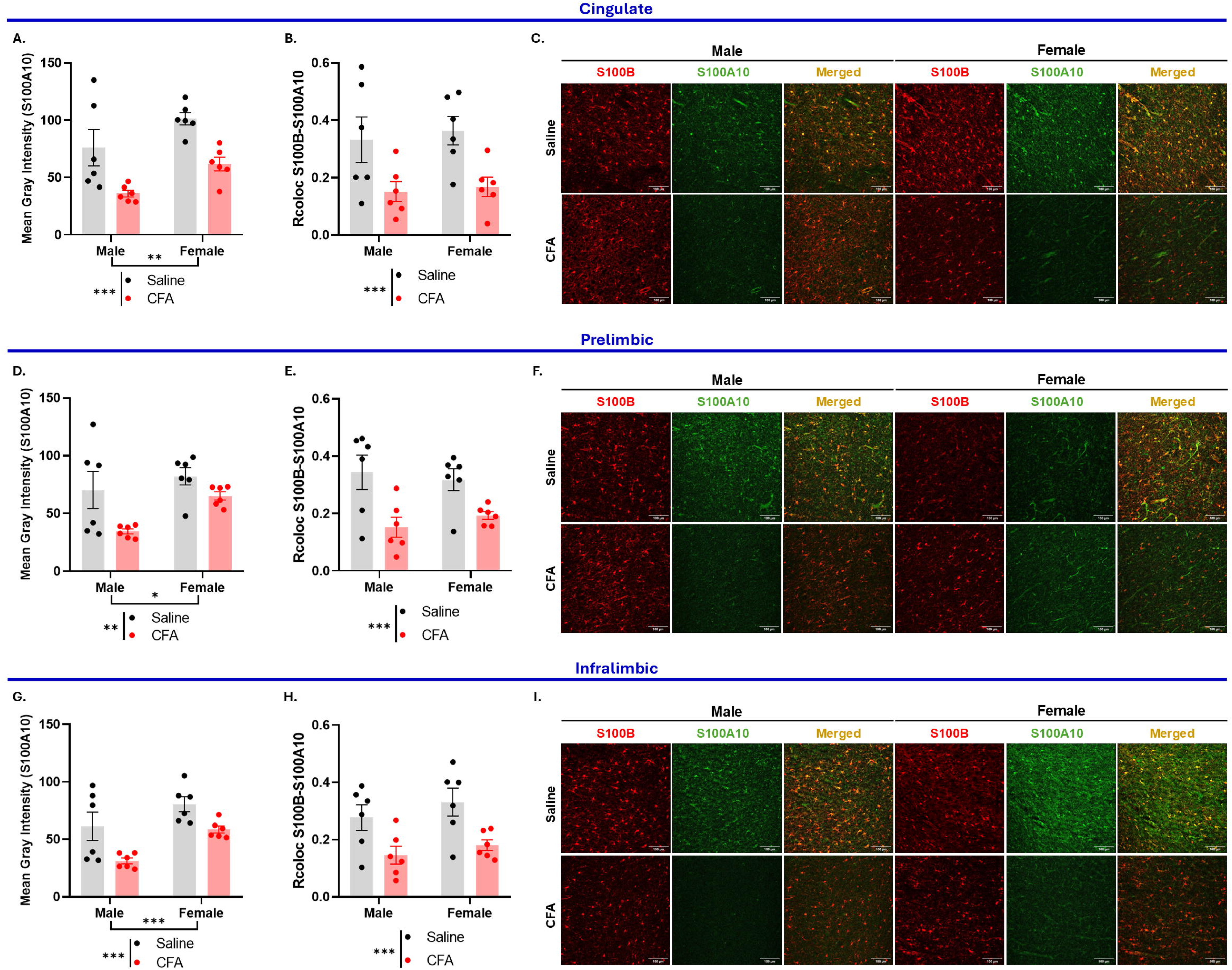
Persistent inflammatory pain significantly decreases S100A10 immunoreactivity and its colocalization with S100B in the PFC. Mean ± SEM of mean gray intensity of S100A10 in CgL **(A)**, PrL **(D)** and IL **(G)** 7 days after saline/CFA injection. Quantification of S100B/S100A10 expressed as mean ± SEM of Pearson’s correlation coefficient in CgL **(B)**, PrL **(E)** and IL **(H)** 7 days after saline/CFA injection. Representative images showing S100B (red) and S100A10 (green) immunoreactivity, together with merged images (yellow) in the CgL **(C)**, PrL **(F)** and IL **(I)** cortex. *p<0.05, **p<0.01, ***p<0.005 (two-way ANOVA followed by Bonferroni multiple comparisons or type III Wald chi-square test). Grey bars represent animals injected with saline whereas red bars represent animals injected with CFA. Points represent the individual data from each animal within each group (n=6/group). CFA, complete Freund adjuvant; S100A10, S100 calcium-binding protein A10; S100B, S100 calcium-binding protein B.

Comparable results were obtained using Mander’s overlap coefficients, which are provided in Figure S3.

### 3.3. Persistent inflammatory pain induces alterations in glutamate-related mechanisms in the PFC and NAc

To further investigate the functional implications of the astrocytic alterations observed in the PFC, we next examined several components of the glutamatergic system, including astrocytic glutamate transporters, glutamate levels and glutamate receptors expression.

#### 3.3.1. Astrocytic glutamate transporters remain unaltered in PFC following inflammatory pain

Glutamate aspartate transporter (GLAST) and glutamate transporter-1 (GLT-1) are the two major astrocytic glutamate transporters responsible for the uptake of extracellular glutamate, thereby contributing to glutamate homeostasis and preventing excitotoxicity (Jurga *et al*. 2021). In contrast, the cystine/glutamate antiporter (xCT) regulates extracellular glutamate levels through the exchange of intracellular glutamate for extracellular cystine (Ottestad-Hansen *et al*., 2018).

As shown in Figure 3A and 3C, the expression of GLT-1 and xCT exhibited a significant sex-dependent pattern. Statistical tests revealed a significant main effect of sex (Wald chi-square GLT-1: Wald χ²(1)=5.254 p= 0.022; two-way ANOVA xCT: F(1,25)=5.354, p=0.029), with female rats displaying higher expression of both proteins than males, independent of inflammatory pain. In contrast, GLAST expression (Figure 3B) showed a significant sex × pain interaction. Bonferroni post hoc analysis demonstrated that control females expressed significantly higher GLAST levels than control males (p=0.036), indicating a sex-dependent pattern of expression under basal conditions. Statistical values for the main effects and interaction are summarized in Table S1.

**Figure 3.**
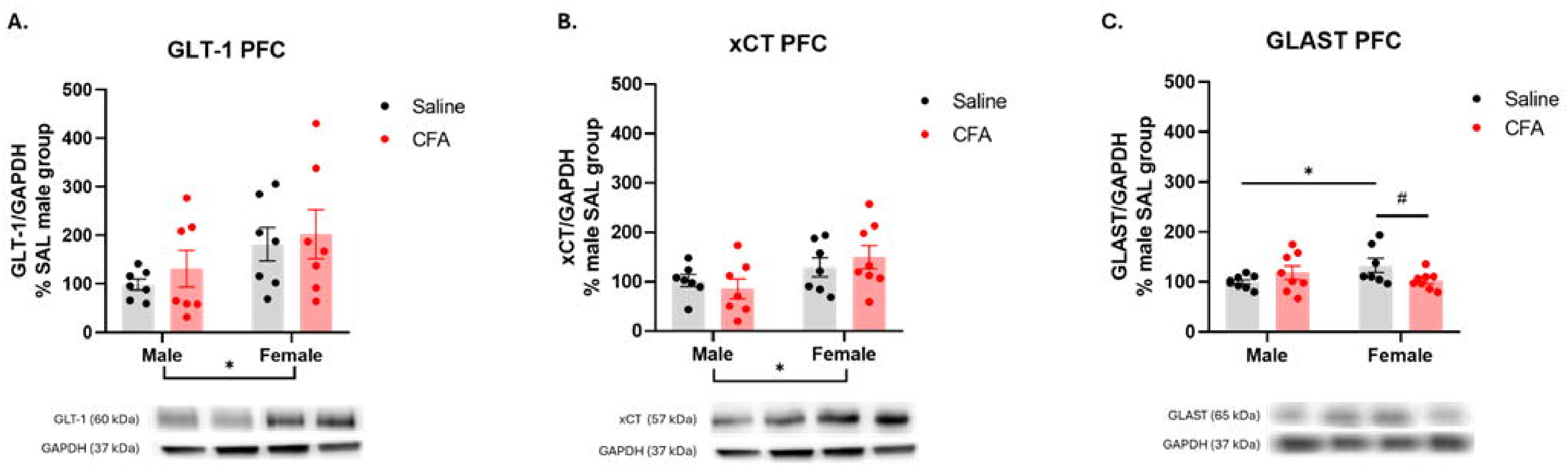
Sex-dependent expression of astrocytic glutamate transporters in PFC. **A)** Mean ± SEM of GLT-1 relative levels in % from control male group in PFC 7 days after saline/CFA injection. **B)** Mean ± SEM of GLAST relative levels in % from control male group in PFC 7 days after saline/CFA injection. **C)** Mean ± SEM of xCT relative levels in % from control male group in PFC 7 days after saline/CFA injection. *p<0.05 (two-way ANOVA followed by Bonferroni multiple comparisons or type III Wald chi-square test). Grey bars represent animals injected with saline whereas red bars represent animals injected with CFA. Points represent the individual data from each animal within each group (n=8/group). CFA, complete Freund adjuvant; GLT-1, glutamate transporter 1; GLAST, glutamate-aspartate transporter; xCT, cystine/glutamate antiporter.

#### 3.3.2. MRS reveals no alteration in PFC glutamate levels in inflammatory pain

Representative ^1^H-MRS spectra acquired from the PFC of female and male rats in the experimental groups are shown in Figure 4. The peak observed at 3.0 ppm corresponds to Cr, whose levels are considered stable thought the brain and is therefore used as internal reference (Hall *et al*., 2012). Glutamate does not give a prominent single peak, instead, two signals were identified: one centered at 2.34 ppm and a second at approximately 3.74 ppm, the latter probably showing overlapping signals from glutamate and glutamine (Buonocuore and Maddhock, 2015).

**Figure 4.**
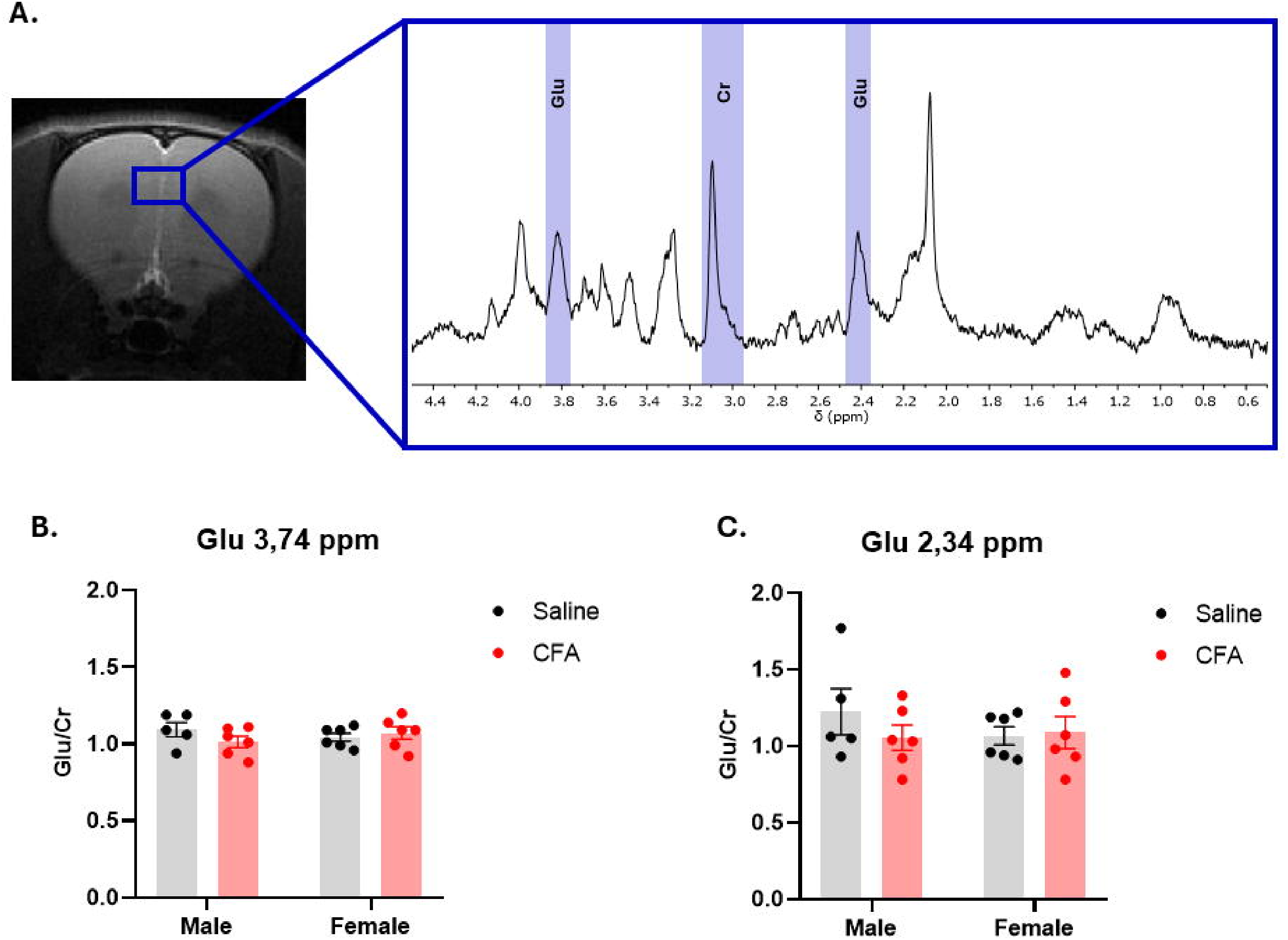
Persistent inflammatory pain does not alter PFC glutamate levels measured by MRS. **A)** Representative magnetic resonance image showing the voxel placement in PFC, together with the corresponding ^1^H-MRS 7 days after saline/CFA injection. Glutamate and creatine resonances are indicated. **B)** Mean ± SEM of the Glu/Cr ratio calculated from the glutamate signal at 3,74 ppm. **C)** Mean ± SEM of the Glu/Cr ratio calculated from the glutamate signal at 2,34 ppm. Grey bars represent animals injected with saline whereas red bars represent animals injected with CFA. Points represent the individual data from each animal within each group (n=6/group). CFA, complete Freund adjuvant; PFC, prefrontal cortex; Glu, glutamate; Cr, creatine.

PFC showed no significant Glu/Cr concentration ratio difference between pain, sex, or their interaction at either the 2.34 ppm or the 3.74 ppm peaks (Table S1).

#### 3.3.3. Inflammatory pain leads to changes in glutamatergic signaling and neuroplasticity in PFC and NAc

EGR1, a transcription factor used as a marker of neural activity and plasticity, was assessed by immunohistochemistry in the PFC of male and female rats to investigate the effects of persistent inflammatory pain (Figure 5A). Two-way ANOVA revealed a significant main effect of inflammatory pain on the number of EGR1-positive nuclei in both the CgL (Figure 5B) and the PrL (Figure 5C) cortex (F(1,22)=6.948, p=0.015; F(1,22)=7,799, p=0.025, respectively). Furthermore, EGR1 expression in the IL showed a sex-dependent pattern (Figure 5D; F(1,24)=13.598, p=0.001).

**Figure 5.**
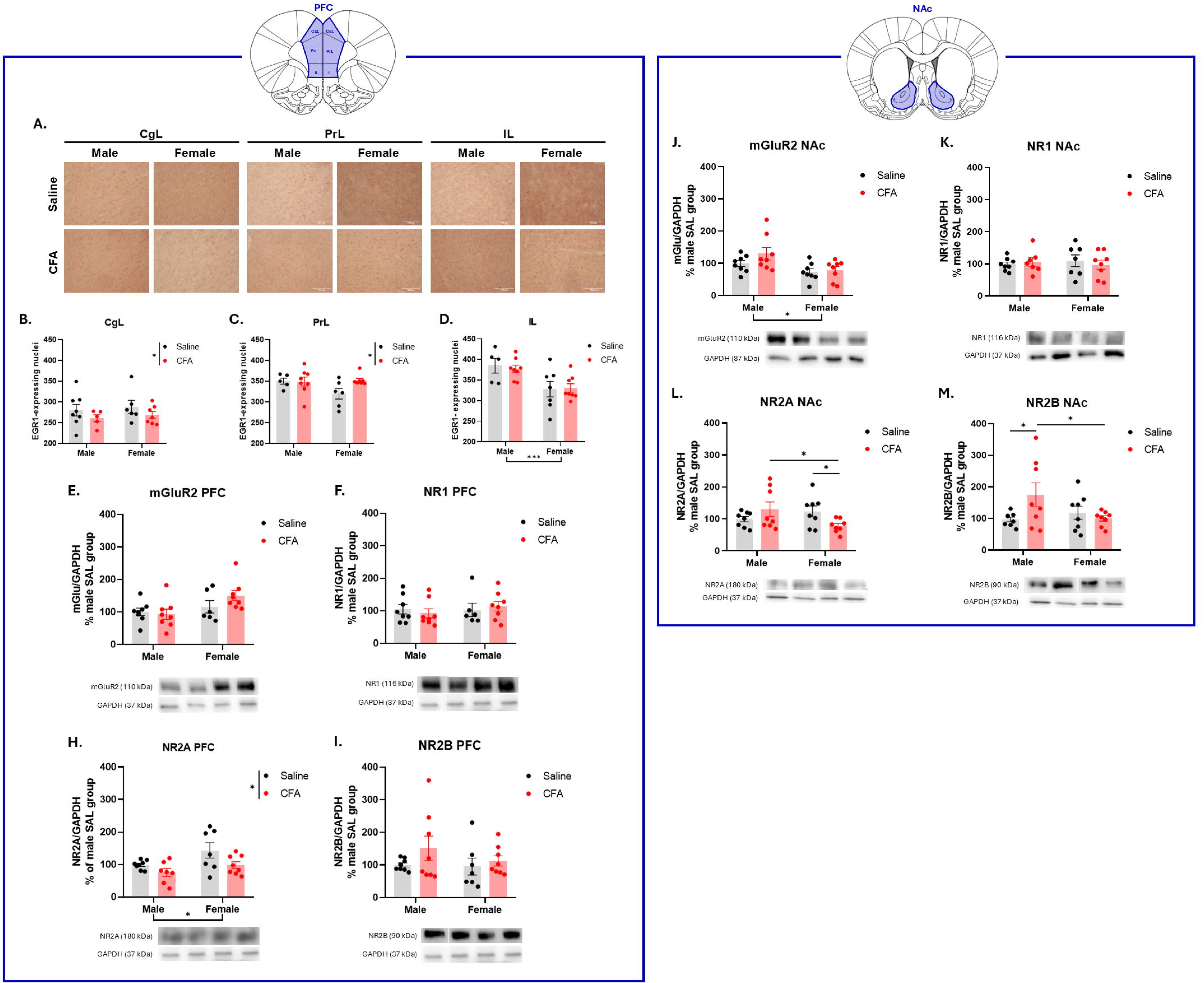
CFA-induced persistent inflammatory pain alters glutamatergic signalling and neuroplasticity in the PFC and NAc. PFC (left) and NAc (right) data expressed as mean ± SEM of mGluR2 **(A, E)**, NR1 **(B, F)**, NR2A **(C, G)** and NR2B **(D, H)** relative levels in % from control male group in 7 days after saline/CFA injection. *p<0.05 (Kruskal-Wallis or two-way ANOVA followed by Bonferroni multiple comparisons or type III Wald chi-square test). Grey bars represent animals injected with saline whereas red bars represent animals injected with CFA. Points represent the individual data from each animal within each group (n=8/group). CFA, complete Freund adjuvant; mGluR2, metabotropic glutamate receptor 2; NR1, NMDA receptor subunit 1; NR2A, NMDA receptor subunit 2A; NR2B, NMDA receptor subunit 2B.

The metabotropic glutamate receptor 2 (mGluR2) expression was studied in the PFC of male and female rats under saline and CFA conditions (Figure 5E). There are not significant differences in the levels of this receptor between conditions and their interaction.

As shown in Figure 5, NMDAR subunits expression was also studied in PFC. NR1 expression in the PFC was not affected by inflammatory pain, sex, or their interaction (Figure 5F). Likewise, NR2B protein levels remained unchanged across experimental groups (Figure 5H). In contrast, two-way ANOVA revealed significant main effects of both inflammatory pain (F(1,26)=6.143, p=<0.001) and sex (F(1,26)=5.944, p=0.022) on NR2A expression (Figure 5G). Inflammatory pain significantly reduced NR2A expression, while female rats exhibited higher NR2A levels than males regardless of pain.

Given the plastic changes in NMDARs in PFC and the functional relevance of the glutamatergic projection from PFC to NAc, we next explored the expression of glutamate receptors in the NAc (Figure 5). The results revealed a reduced expression of mGluR2 in females compared with males, whereas no significant differences were observed in the pain condition (Figure 5I). NR1 expression in the NAc was not affected by inflammatory pain, sex, or their interaction (Figure 5J). In contrast, Wald chi-squared revealed significant main effects of the interaction between inflammatory pain and sex on NR2A and NR2B expression (Figure 5K and 5L). Bonferroni post hoc analysis revealed a significant decrease in NR2A levels of CFA-treated females compared to their control (p=0.009). Conversely, CFA-treated males showed significantly higher NR2B expression than their saline-treated counterparts (p= 0.031).

The statistics and p values corresponding to the main effects of sex and inflammatory pain, as well as their interaction, are summarized in Table S1.

### 3.4. Effects of CFA-induced inflammatory pain on cognitive performance

The NOR task evaluates the rodents’ ability to recognize a novel object in the environment. Two-way ANOVA revealed no significant effects of sex, inflammatory pain or their interaction on the preference index (Figure 6; two-way ANOVA statistics in Table S1).

**Figure 6.**
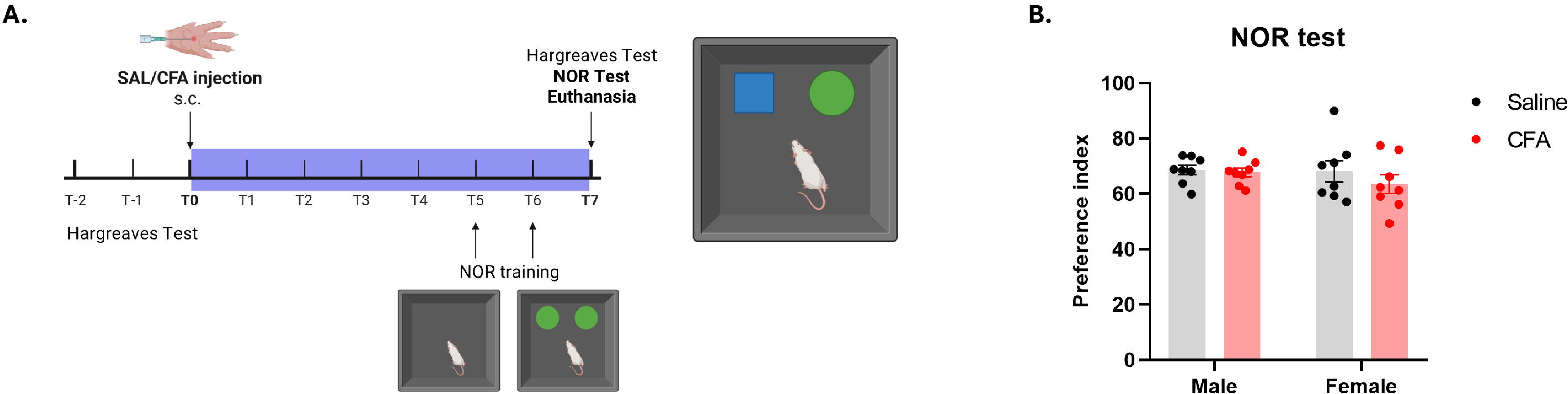
No significant effects of persistent inflammatory pain in Novel Object Recognition (NOR) test. **A)** Schematic of the experimental design. **B)** NOR preference index. Data expressed as mean ± SEM of preference index 7 days after saline/CFA injection. Grey bars represent animals injected with saline whereas red bars represent animals injected with CFA. Points represent the individual data from each animal within each group (n=8/group). CFA, complete Freund adjuvant; NOR, novel object recognition.

Spatial learning and memory were evaluated using the Barnes Maze test (Figure 7). During the acquisition phase, male rats took longer to reach the target hole at the first day of training, in comparison to female rats (Figure 7; two-way ANOVA with repeated measures, F(1,16)=24.023 p<0.001). Moreover, there is no difference between saline or CFA-treated animals in the latency time, indicating learning in all groups (Table S1).

**Figure 7.**
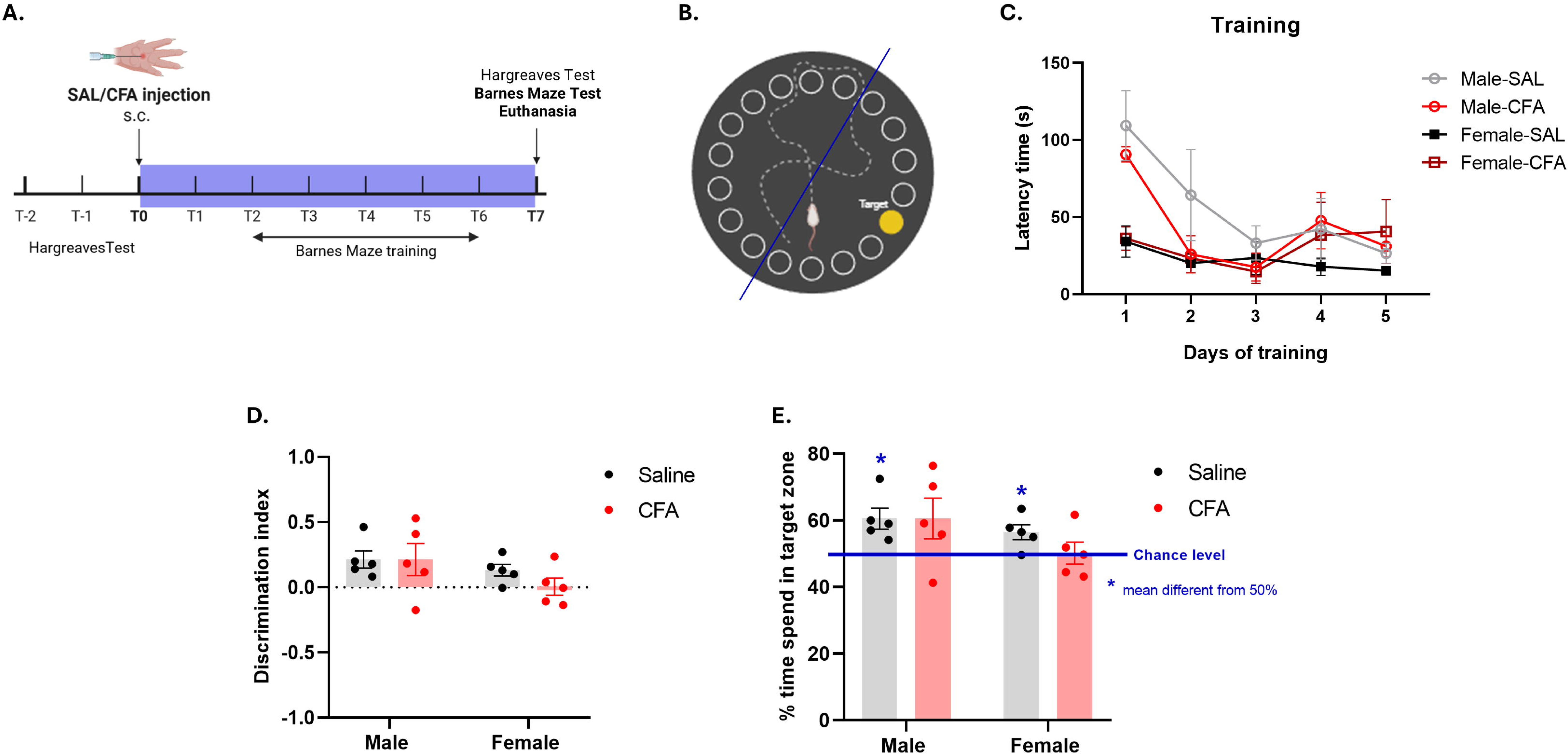
Impact of persistent inflammatory pain in the Barnes maze test. **A)** Schematic of the experimental design. **B)** Barnes maze apparatus divided in target and opposite zone. **C)** Latency to locate the escape cage during acquisition training expressed as mean ± SEM in seconds. **D)** Discrimination index expressed as mean ± SEM 7 days after saline/CFA injection. **E)** Percentage of the time spend in the target zone expressed as mean ± SEM 7 days after saline/CFA injection. Chance percentage of time spent per zone is 50% and it is represented as a line in the graph. *p<0.05 (one way ANOVA). Grey bars represent animals injected with saline whereas red bars represent animals injected with CFA. Points represent the individual data from each animal within each group (n=5/group). CFA, complete Freund adjuvant.

The acquisition probe trial was done 24h after the last training session. The discrimination index did not differ between sexes or treatment, and no interaction was observed. Likewise, the percentage of time spent in the target zone (which previously contained the target hole) was comparable across experimental groups (two-way ANOVA results in Table S1).

To determine whether animals searched the target zone above chance level, the percentage of time spent in the target zone was compared with the theoretical chance value of 50% using one-sample t-tests (Figure 7E). Saline-treated animals spent significantly more than 50% of the trial in the target zone (male: t(4)=3.345 p=0.029; female: t(4)=2.893 p=0.044), indicating successful spatial memory retention. In contrast, CFA-treated animals did not differ from the chance level (male: t(4)=1.740 p=0.157; female: t(4)=0.065 p=0.950), suggesting that their performance was not significantly above chance.

## 4. Discussion

Herein, we provide new insights into the effects of inflammatory pain on astrocyte reactivity, glutamate signaling and cognitive behavior. Persistent inflammatory pain increased the expression of astrocyte markers and reduced the correlation between S100B- and S100A10-positive cells in PFC. Notably, glutamate signaling was also altered, as evidenced through changes in the expression of NMDAR subunits in both the PFC and NAc. Finally, CFA-treated animals showed impaired spatial memory, while recognition memory was spared.

Reactive astrogliosis occurs in response to CNS lesions, noxious stimulation or inflammation (Liddelow *et al.,* 2017; Ji *el al.,* 2018; Li *et al.,* 2020). This phenomenon is related to several biochemical changes, including (i) the upregulation of intermediate filaments proteins such as GFAP; (ii) increased expression of intracellular signaling molecules and (iii) enhanced production of proinflammatory mediators (Li *et al*., 2019; Chen *et al*., 2022; McKenzie *et al*., 2025). In models of neuropathic pain, increased GFAP expression is commonly observed in the spinal cord, whereas astrocytic responses in supraspinal pain-related structures remain less well characterized. In this regard, increased GFAP and S100B expression has been reported in the periaqueductal gray (PAG), a key structure involved in the descending modulation of pain, 7 days after CFA injection (Whang *et al.,* 2024). In line with these observations, we found that there was a significant increase in GFAP and S100B-positive cells across the PFC subregions in the CFA-treated rats at 7 days post-injection compared to saline-injected rats, suggesting an astrocytic response within supraspinal pain-related circuitry.

Importantly, reactive astrocytes can adopt heterogeneous, context-dependent molecular states that vary across inflammatory conditions, brain regions, and disease stages (Hasel *et al.,* 2021). In models of neuroinflammation, S100A10 expression has been associated with an anti-inflammatory or homeostatic response, whereas increased C3 expression has been associated with enhanced inflammatory signaling (Lawrence *et al*., 2023; Scheld *et al*., 2026). Taking this into account, we investigated the relationship between S100B and C3 and S100A10, respectively, in the PFC. 7 days after CFA administration, the correlation between S100B and C3 was not significantly altered in any of the PFC subregions examined. However, the correlation between S100B and S100A10 was significantly reduced in CFA-treated animals compared with saline controls in the CgL, PrL, and IL. Given the association of S100A10 with anti-inflammatory and homeostatic processes, this reduction may indicate a decreased contribution of S100A10-associated features to the reactive astrocyte response in the PFC during inflammatory pain. Previous evidence has also reported reduced S100A10 expression in models of chronic post-surgical pain, although these findings were obtained in the spinal cord (Li *et al*., 2020). In contrast, considerably less is known about the molecular heterogeneity of reactive astrocytes in supraspinal regions involved in pain processing. Our findings suggest that persistent inflammatory pain may selectively affect specific features of astrocyte reactivity in the PFC, highlighting the heterogeneous nature of the astrocytic response.

Glutamate homeostasis may be compromised by alterations in the expression and function of glial glutamate transporters (Milligan and Watkins,2009; Lawrence *et al*., 2023). In neuropathic pain models, reduced expression of GLT-1 and GLAST in the spinal cord, together with increased expression of system xCT, have been associated with impaired glutamate uptake and enhanced excitatory transmission (Milligan and Watkins, 2009; Beckers et al., 2024). However, glutamate transporter regulation appears to depend on both anatomical brain region and course of persistent inflammatory pain. For instance, GLT-1 expression in the rostral ventromedial medulla (RVM) following CFA administration shows a biphasic pattern, with no significant differences at 7 days but a reduction at 14 days (Guo *et al*., 2019). Consistent with this temporal and regional regulation, we did not observe significant changes in GLT-1, GLAST and xCT expression in the PFC at 7 days after CFA administration. Interestingly, our results revealed clear sex-dependent differences, with females showing higher levels of GLT-1, GLAST and xCT in the PFC than males, independently of CFA treatment. These differences could influence how males and females respond to conditions that challenge glutamate homeostasis, potentially contributing to sex-specific vulnerability to glutamatergic dysregulation including our specific case of the presence of persistent inflammatory pain. However, whether these differences in transporter expression translate into functional differences in glutamate regulation remains to be determined.

Consistent with the lack of changes in glutamate transporter expression, ^1^H-MRS analysis revealed no significant differences in the Glu/Cr ratio in the PFC of CFA-treated animals. At 7 days after CFA administration, inflammatory pain does not appear to produce a detectable alteration in overall prefrontal glutamatergic metabolism, despite the astrocytic response observed in this region. Previous ^1^H-MRS studies have reported variable alterations in glutamatergic metabolism in pain-related structures across pain conditions, including both increased and reduced glutamate levels (Feraco *et al*., 2011; Naylor *et al.,* 2019), as well as no significant changes in the PFC (Bilbao *et al.,* 2018; Hansen *et al*., 2019). Together, these findings suggest that the astrocytic response to inflammatory pain at this stage is not necessarily accompanied by detectable changes in global PFC glutamatergic metabolism. This dissociation suggests that astrocytic alterations may reflect adaptations to the inflammatory pain state that are independent of substantial changes in overall glutamate homeostasis, highlighting the possibility that astrocytes contribute to pain-related processes through mechanisms beyond glutamate regulation.

Moreover, given the involvement of the PFC in pain processing and its capacity to undergo experience-dependent plastic adaptations, we investigated whether persistent inflammatory pain was associated with changes in neuronal activity-related plasticity markers and glutamatergic signaling. First, we assessed EGR1 expression, an immediate early gene involved in activity-dependent neuronal plasticity. Persistent inflammatory pain produced changes in the number of EGR1-positive nuclei in the CgL and PrL cortex. Furthermore, EGR1 expression in IL was sex dependent. Together, these findings suggest that persistent inflammatory pain is associated with region-specific and sex-dependent adaptations in neuronal activity-related plasticity markers within the PFC, although the functional consequences of these changes remain to be elucidated.

Since glutamatergic neurotransmission is a major regulator of synaptic plasticity, we next examined the expression of glutamate receptors in the PFC and NAc to determine whether these neuronal adaptations were accompanied by changes in glutamatergic signaling. The PFC and NAc are interconnected components of corticostriatal circuits involved not only in pain modulation but also in motivation, reward, and cognitive processes, providing a relevant framework for investigating glutamatergic adaptations in these regions. Group II metabotropic glutamate receptors, including mGluR2, have been implicated in pain modulation, and their pharmacological activation produces antinociceptive effects in rodents (Mazzitelli *et al.,* 2018). Additionally, these receptors contribute to the regulation of synaptic plasticity, including long-term depression, and drug-induced behavioral adaptations (Qian *et al*., 2019). In our study, mGluR2 expression was higher in the NAc of females than males, independently of CFA treatment, whereas inflammatory pain did not significantly affect its expression. This is consistent with previous evidence showing sex differences in mGluR2 expression and function, potentially influenced by gonadal hormones such as estradiol, while mGluR2 expression was not altered in the mPFC in an arthritis model (Kiritoshi and Neugebauer, 2015; Fabian *et al*., 2023).

Furthermore, we observed region- and sex-dependent changes in NMDAR subunits following CFA administration. NMDARs subunit composition contributes to their distinct pharmacological and signaling properties, allowing dynamic regulation of synaptic transmission and plasticity (Paoletti *et al.,* 2013). NR1 expression was not altered by persistent inflammatory pain in either the PFC or NAc, suggesting that overall NMDAR expression was preserved. The changes in NR2 subunits are more consistent with remodeling of NMDAR composition rather than a general change in receptor abundance. Although GluN2A and GluN2B have been associated with different forms of synaptic plasticity, their functional effects depend on receptor localization, subunit composition, and patterns of synaptic activity (Paoletti *et al*., 2013; Mony and Paoletti, 2023).

In the PFC, NR2A expression was higher in females under basal conditions but was reduced following CFA administration. In contrast to the sex-dependent difference in mGluR2, this change was associated with inflammatory pain, indicating that sex differences in glutamatergic signaling may either be present at baseline or emerge as sex-dependent adaptations to pain. In the NAc, females exposed to CFA also showed reduced GluN2A expression, whereas males showed increased GluN2B expression. Thus, inflammatory pain was associated with distinct, sex-dependent changes in NMDAR subunit composition across the PFC–NAc circuit. These changes do not necessarily imply a simple increase or decrease in glutamatergic transmission but may modify the properties and signaling of NMDAR-mediated responses, including their temporal dynamics (Chen *et al.,* 2021).

Given the role of the PFC–NAc pathway in pain modulation and its contribution to cognition and motivation, the observed NMDAR adaptations may have broader functional relevance (Lee *et al.,* 2015; Martinez *et al.,* 2017). The PFC is critically involved in cognitive processes such as working memory and recognition memory, which are influenced by NMDAR-dependent neurotransmission (Morici *et al*., 2015; Mcquail *et al*., 2016). Although CFA-induced cognitive alterations have been reported at different time points, their presence appears to depend on the experimental conditions and behavioral paradigm (Gaspar *et al*., 2021; Rahmani *et al*., 2022).

In our study, CFA-induced inflammatory pain did not significantly affect recognition memory in the NOR test, as indicated by the preference index. Regarding spatial memory assessed using the Barnes Maze, no significant difference was detected between saline- and CFA-treated animals in the percentage of time spent in the target zone. However, saline-treated animals spent significantly more time in the target zone than expected by chance, whereas CFA-treated animals did not show a significant preference for the target location. This pattern may indicate altered retrieval of the target location following inflammatory pain, although the absence of a significant between-group difference warrants cautious interpretation. These findings may also reflect differences in the contribution of the PFC to the cognitive processes assessed by each task. While the PFC plays a relatively limited role in classical NOR, it contributes to spatial navigation, strategy selection and behavioral flexibility during Barnes maze performance. Thus, the greater involvement of the PFC in the Barnes maze may help explain why inflammatory pain was associated with a possible alteration in spatial memory performance but not recognition memory. Differences between our findings and previous reports may reflect methodological factors, including the behavioral paradigm, time point, and experimental conditions such as the light-dark cycle. Importantly, the time point at which cognitive performance is assessed may also be a relevant factor when comparing our findings with previous studies. In the present study, cognitive function was evaluated 7 days after CFA injection, capturing a specific phase of the inflammatory response. However, the inflammatory process is dynamic, with temporal changes in the production of pro-inflammatory cytokines and glial activation (Li *et al.,* 2020; Blossom *et al.,* 2025) that may differentially influence neuronal function and cognitive processes over the course of inflammation. Together, these findings suggest that the cognitive effects of inflammatory pain may depend on the cognitive domain and behavioral paradigm assessed, rather than reflecting a generalized impairment of cognitive function (Cardoso-Cruz *et al.,* 2013; Yue *et al.,* 2023).

Overall, our findings indicate that persistent inflammatory pain induces complex, sex- and region-dependent adaptations in astrocytic and glutamatergic signaling in the PFC and NAc. Although overall glutamate homeostasis in the PFC appeared relatively preserved, changes in astrocytic phenotype and NMDAR subunit composition may contribute to altered pain processing and cognitive function. Future studies should investigate the temporal evolution and functional relevance of these changes, particularly their contribution to sex-dependent PFC-NAc glutamatergic signaling and behavioral outcomes.

## ACKNOWLEDGEMENTS

We would like to thank the personnel of the Animal facilities (SCSIE) at the University of Valencia for their help and effort in assuring animal welfare.

## FUNDING INFORMATION

This study has been supported by Spanish Ministerio de Ciencia e Innovación (Lucía Hipólito), PID2022-137803NB-I00 and ERA-NET NEURON-AEI, PCI2025-163264 (Lucía Hipólito). Paula Andrés-Herrera is supported by an Atracció de Talent PhD Fellowship from the University of Valencia (UV-INV-PREDOC-2228523).

## CONFLICT OF INTEREST STATEMENT

The authors declare no conflicts of interest.

## DATA AVAILABILITY STATEMENT

The raw data supporting the conclusions of this article will be made available by the authors without undue reservation.

---

**Figure S1. Validation of the CFA inflammatory pain model. A)** Mechanical nociception threshold in male and female, expressed as mean ± SEM of paw withdrawal in grams (n=8/group). Data were collected prior to the saline/CFA injection (0) and 7 days after saline/CFA injection (7). **B)** Thermal nociception threshold in male and female, expressed as mean ± SEM of paw withdrawal in seconds (n=8/group). Data were collected prior to the saline/CFA injection (0) and 7 days after saline/CFA injection (7). **C)** Paw thickness measured in mm 7 days after saline/CFA injection (n=13/group). ***p<0.005 (ANOVA for repeated measures or two-way ANOVA followed by Bonferroni multiple comparisons). Black and grey lines/bars represent animals injected with saline whereas red and maroon lines/bars represent animals injected with CFA. Points represent the individual data from each animal within each group. CFA, complete Freund adjuvant.

**Figure S2. Persistent inflammatory pain does not alter C3 immunoreactivity or its colocalization with S100B in the PFC.** Mean ± SEM of mean gray intensity of C3 in CgL **(A)**, PrL **(D)** and IL **(G)** 7 days after saline/CFA injection. Quantification of S100B/C3 expressed as mean ± SEM of Pearson’s correlation coefficient in CgL **(B)**, PrL **(E)** and IL **(H)** 7 days after saline/CFA injection. Representative images showing S100B (red) and C3 (green) immunoreactivity, together with merged images (yellow) in the CgL **(C)**, PrL **(F)** and IL **(I)** cortex. Grey bars represent animals injected with saline whereas red bars represent animals injected with CFA. Points represent the individual data from each animal within each group (n=6/group). CFA, complete Freund adjuvant; C3, complement component 3; S100B, S100 calcium-binding protein B.

**Figure S3.** Persistent inflammatory pain differentially affects S100B/C3 and S100B/S100A10 colocalization across PFC regions, as assessed by Mander’s coefficients. Mean ± SEM of Manders’ colocalization coefficients (M1 and M2) between S100B/C3 (left) and S100B/S100A10 (right) across the different PFC regions following saline or CFA injection. *p<0.05, **p<0.01, ***p<0.005 (two-way ANOVA followed by Bonferroni multiple comparisons or Kruskal-Wallis test). Grey bars represent animals injected with saline whereas red bars represent animals injected with CFA. Points represent the individual data from each animal within each group (n=6/group). CFA, complete Freund adjuvant; C3, complement component 3; S100A10, S100 calcium-binding protein A10; S100B, S100 calcium-binding protein B.

## Notes

### Competing Interest Statement

The authors have declared no competing interest.

