## Supplementary material for "Astrocytic remodeling and sex-dependent glutamatergic adaptations in the prefrontal cortex and nucleus accumbens in a preclinical model of persistent inflammatory pain": suplementary material: Table S1.docx

**Table S1.** Summary of statistical test results.

| **Variable** | **Brain region** | **Test applied** | **Effect** | **Statistic** | **Result** | **Post-hoc** |
| --- | --- | --- | --- | --- | --- | --- |
| Von Frey test | n/a | Repeated measures | Time | F(1,28)=103,462 | p<0,001 |  |
|  |  |  | Sex | F(1,28)=0,157 | p=0,695 |  |
|  |  |  | Pain | F(1,28)=14,074 | p=0,001 |  |
|  |  |  | Time*Pain | F(1,28)=116,783 | p<0,001 | CFA-0 vs CFA-7d p<0,001 |
|  |  |  | Time*Sex | F(1,28)=0,461 | p=0,503 |  |
|  |  |  | Time*Sex*pain | F(1,28)=0,002 | p=0,965 |  |
| Hargreaves test | n/a | Repeated measures | Time | F(1,28)=73,741 | p<0,001 |  |
|  |  |  | Sex | F(1,18)=0,017 | p=0,897 |  |
|  |  |  | Pain | F(1,28)=56,479 | p<0,001 |  |
|  |  |  | Time*Pain | F(1,28)=95,995 | p<0,001 | CFA-0 vs CFA-7d p<0,001 |
|  |  |  | Time*Sex | F(1,28)=2,269 | p=0,143 |  |
|  |  |  | Time*Sex*pain | F(1,28)=0,920 | p=0,346 |  |
| Paw thickness | n/a | Two-way ANOVA | Sex | F(1,48)=0,822 | p=0,369 |  |
|  |  |  | Pain | F(1,48)=186,050 | p<0,001 |  |
|  |  |  | Sex*pain | F(1,48)=4,598 | p=0,037 | SAL-M vs SAL-F p=0,036; SAL-M vs SAL-F p<0,001; CFA-M vs CFA-F p<0,001 |
| GFAP (MGI) | CgL | Two-way ANOVA | Sex | F(1,24)=0,454 | p=0,507 |  |
|  |  |  | Pain | F(1,24)=7,051 | p=0,014 |  |
|  |  |  | Sex*pain | F(1,24)=0,073 | p=0,073 |  |
| GFAP (MGI) | PrL | Two-way ANOVA | Sex | F(1,24)=0,824 | p=0,373 |  |
|  |  |  | Pain | F(1,24)=9,007 | p=0,006 |  |
|  |  |  | Sex*pain | F(1,24)=0,423 | p=0,521 |  |
| GFAP (MGI) | IL | Two-way ANOVA | Sex | F(1,24)=0,276 | p=0,604 |  |
|  |  |  | Pain | F(1,24)=4,758 | p=0,038 |  |
|  |  |  | Sex*pain | F(1,24)=0,017 | p=0,897 |  |
| S100B-positive cells | CgL | Two-way ANOVA | Sex | F(1,26)=0,018 | p=0,895 |  |
|  |  |  | Pain | F(1,26)=3,002 | p=0,095 |  |
|  |  |  | Sex*pain | F(1,26)=0,740 | p=0,397 |  |
| S100B-positive cells | PrL | Two-way ANOVA | Sex | F(1,25)=0,859 | p=0,363 |  |
|  |  |  | Pain | F(1,25)= 14,195 | p=0,001 |  |
|  |  |  | Sex*pain | F(1,25)=3,416 | p=0,076 |  |
| S100B-positive cells | IL | Two-way ANOVA | Sex | F(1,25)=0,584 | p=0,452 |  |
|  |  |  | Pain | F(1,25)=17,647 | p<0,001 |  |
|  |  |  | Sex*pain | F(1,25)=10,792 | p=0,003 |  |
| C3 (MGI) | CgL | Two-way ANOVA | Sex | F(1,19)= 2,252 | p=0,150 |  |
|  |  |  | Pain | F(1,19)= 0,040 | p=0,843 |  |
|  |  |  | Sex*pain | F(1,19)=1,032 | p=0,322 |  |
| C3 (MGI) | PrL | Two-way ANOVA | Sex | F(1,20)=0,862 | p=0,364 |  |
|  |  |  | Pain | F(1,20)=0,031 | p=0,862 |  |
|  |  |  | Sex*pain | F(1,20)=3,750 | p=0,067 |  |
| C3 (MGI) | IL | Two-way ANOVA | Sex | F(1,20)=3,199 | p=0,089 |  |
|  |  |  | Pain | F(1,20)=2,546 | p=0,126 |  |
|  |  |  | Sex*pain | F(1,20)=0,918 | p=0,349 |  |
| PCC S100B-C3 | CgL | Generalized linear model | Sex | Wald χ²(1)=0,070 | p=0,792 |  |
|  |  |  | Pain | Wald χ²(1)=3,304 | p=0,069 |  |
|  |  |  | Sex*pain | Wald χ²(1)=0,364 | p=0,547 |  |
| PCC S100B-C3 | PrL | Two-way ANOVA | Sex | F(1,20)=2,741 | p=0,113 |  |
|  |  |  | Pain | F(1,20)=0,446 | p=0,512 |  |
|  |  |  | Sex*pain | F(1,20)=0,408 | p=0,530 |  |
| PCC S100B-C3 | IL | Generalized linear model | Sex | Wald χ²(1)=0,191 | p=0,662 |  |
|  |  |  | Pain | Wald χ²(1)=2,885 | p=0,089 |  |
|  |  |  | Sex*pain | Wald χ²(1)=0,973 | p=0,324 |  |
| M1 S100B-C3 | CgL | Kruskal-Wallis | Sex |  | p=0,196 |  |
|  |  |  | Pain |  | p=0,758 |  |
| M2 S100B-C3 | CgL | Kruskal-Wallis | Sex |  | p=0,166 |  |
|  |  |  | Pain |  | p=1,66 |  |
| M1 S100B-C3 | PrL | Kruskal-Wallis | Sex |  | p=0,644 |  |
|  |  |  | Pain |  | p=0,453 |  |
| M2 S100B-C3 | PrL | Kruskal-Wallis | Sex |  | p=0,514 |  |
|  |  |  | Pain |  | p=0,07 |  |
| M1 S100B-C3 | IL | Kruskal-Wallis | Sex |  | p=0,204 |  |
|  |  |  | Pain |  | p=0,299 |  |
| M2 S100B-C3 | IL | Kruskal-Wallis | Sex |  | p=1,00 |  |
|  |  |  | Pain |  | p=1,00 |  |
| S100A10 (MGI) | CgL | Generalized linear model | Sex | Wald χ²(1)=9,772 | p=0,002 |  |
|  |  |  | Pain | Wald χ²(1)=23,805 | p<0,001 |  |
|  |  |  | Sex*pain | Wald χ²(1)=0,001 | p=0,976 |  |
| S100A10 (MGI) | PrL | Generalized linear model | Sex | Wald χ²(1)=6,510 | p=0,011 |  |
|  |  |  | Pain | Wald χ²(1)=10,060 | p=0,002 |  |
|  |  |  | Sex*pain | Wald χ²(1)=1,309 | p=0,253 |  |
| S100A10 (MGI) | IL | Generalized linear model | Sex | Wald χ²(1)=12,439 | p<0,001 |  |
|  |  |  | Pain | Wald χ²(1)=15,739 | p<0,001 |  |
|  |  |  | Sex*pain | Wald χ²(1)=0,379 | p=0,558 |  |
| PCC S100B-S100A10 | CgL | Generalized linear model | Sex | Wald χ²(1)=0,247 | p= 0,619 |  |
|  |  |  | Pain | Wald χ²(1)=15,430 | p<0,001 |  |
|  |  |  | Sex*pain | Wald χ²(1)=0,023 | p= 0,880 |  |
| PCC S100B-S100A11 | PrL | Generalized linear model | Sex | Wald χ²(1)=0,044 | p= 0,833 |  |
|  |  |  | Pain | Wald χ²(1)=18,636 | p<0,001 |  |
|  |  |  | Sex*pain | Wald χ²(1)=0,809 | p= 0,368 |  |
| PCC S100B-S100A12 | IL | Two-way ANOVA | Sex | F(1,20)= 1,398 | p=0,251 |  |
|  |  |  | Pain | F(1,20)= 14,059 | p=0,001 |  |
|  |  |  | Sex*pain | F(1,20)=0,067 | p=0,799 |  |
| M1 S100B-S100A10 | CgL | Two-way ANOVA | Sex | F(1,19)= 0,255 | p=0,620 |  |
|  |  |  | Pain | F(1,19)= 0,928 | p=0,347 |  |
|  |  |  | Sex*pain | F(1,19)=6,366 | p=0,021 | SAL-M vs SAL-F p=0,041; SAL-F vs CFA-F p=0,021 |
| M2 S100B-S100A10 | CgL | Two-way ANOVA | Sex | F(1,19)= 0,745 | p=0,399 |  |
|  |  |  | Pain | F(1,19)= 2,074 | p=0,166 |  |
|  |  |  | Sex*pain | F(1,19)=7,078 | p=0,015 | CFA-M vs CFA-F p=0,025; SAL-F vs CFA-F p=0,008 |
| M1 S100B-S100A10 | PrL | Two-way ANOVA | Sex | F(1,19)= 14,213 | p=0,001 |  |
|  |  |  | Pain | F(1,19)=13,485 | p=0,002 |  |
|  |  |  | Sex*pain | F(1,19)=0,507 | p=0,485 |  |
| M2 S100B-S100A10 | PrL | Two-way ANOVA | Sex | F(1,19)=1,178 | p=0,291 |  |
|  |  |  | Pain | F(1,19)=9,984 | p=0,005 |  |
|  |  |  | Sex*pain | F(1,19)=0,147 | p=0,706 |  |
| M1 S100B-S100A10 | IL | Two-way ANOVA | Sex | F(1,19)= 11,961 | p=0,003 |  |
|  |  |  | Pain | F(1,19)=4,771 | p=0,042 |  |
|  |  |  | Sex*pain | F(1,19)=1,029 | p=0,323 |  |
| M2 S100B-S100A10 | IL | Kruskal-Wallis | Sex |  | p=0,951 |  |
|  |  |  | Pain |  | p=0,325 |  |
| GLT-1 (% SAL male group) | PFC | Generalized linear model | Sex | Wald χ²(1)=5,254 | p= 0,022 |  |
|  |  |  | Pain | Wald χ²(1)=0,618 | p=0,432 |  |
|  |  |  | Sex*pain | Wald χ²(1)=0,030 | p=0,863 |  |
| xCT (% SAL male group) | PFC | Two-way ANOVA | Sex | F(1,25)=5,354 | p=0,029 |  |
|  |  |  | Pain | F(1,25)=0,011 | p=0,917 |  |
|  |  |  | Sex*pain | F(1,25)=0,881 | p=0,357 |  |
| GLAST (% SAL male group) | PFC | Two-way ANOVA | Sex | F(1,27)=688 | p=0,414 |  |
|  |  |  | Pain | F(1,27)=0,322 | p=0,575 |  |
|  |  |  | Sex*pain | F(1,27)=5,478 | p=0,027 | SAL-M vs SAL-F p=0,036 |
| Glu 2,34 ppm | PFC | Two-way ANOVA | Sex | p=0,542 | p=0,542 |  |
|  |  |  | Pain | p=0,469 | p=0,469 |  |
|  |  |  | Sex*pain | p=0,351 | p=0,351 |  |
| Glu 3,74 ppm | PFC | Two-way ANOVA | Sex | p=0,938 | p=0,938 |  |
|  |  |  | Pain | p=0,514 | p=0,514 |  |
|  |  |  | Sex*pain | p=0,175 | p=0,175 |  |
| mGluR2 (% SAL male group) | PFC | Two-way ANOVA | Sex | F(1,26)=5,626 | p=0,25 |  |
|  |  |  | Pain | F(1,26)=0,779 | p=0,386 |  |
|  |  |  | Sex*pain | F(1,26)=1,809 | p=0,190 |  |
| NR1 (% SAL male group) | PFC | Two-way ANOVA | Sex | F(1,26)=0,415 | p=0,525 |  |
|  |  |  | Pain | F(1,26)=0,001 | p=0,971 |  |
|  |  |  | Sex*pain | F(1,26)=0,566 | p=0,459 |  |
| NR2A (% SAL male group) | PFC | Two-way ANOVA | Sex | F(1,26)=5,944 | p=0,022 |  |
|  |  |  | Pain | F(1,26)=6,143 | p<0,001 |  |
|  |  |  | Sex*pain | F(1,26)=0,612 | p=0,441 |  |
| NR2B (% SAL male group) | PFC | Kruskal-Wallis | Sex |  | p=0,502 |  |
|  |  |  | Pain |  | p=0,453 |  |
| mGluR2 (% SAL male group) | NAc | Two-way ANOVA | Sex | F(1,28)=8,711 | p=0,006 |  |
|  |  |  | Pain | F(1,28)=1,914 | p=0,177 |  |
|  |  |  | Sex*pain | F(1,28)=1,010 | p=0,324 |  |
| NR1 (% SAL male group) | NAc | Two-way ANOVA | Sex | F(1,26)=0,015 | p=0,904 |  |
|  |  |  | Pain | F(1,26)=0,021 | p=0,887 |  |
|  |  |  | Sex*pain | F(1,26)=0,493 | p=0,489 |  |
| NR2A (% SAL male group) | NAc | Generalized linear model | Sex | Wald χ²(1)=0,927 | p=0,336 |  |
|  |  |  | Pain | Wald χ²(1)=0,253 | p=0,615 |  |
|  |  |  | Sex*pain | Wald χ²(1)=7,114 | p=0,008 | SAL-F vs CFA-F p=0,009 |
| NR2B (% SAL male group) | NAc | Generalized linear model | Sex | Wald χ²(1)=1,661 | p=0,197 |  |
|  |  |  | Pain | Wald χ²(1)=2,065 | p=0,151 |  |
|  |  |  | Sex*pain | Wald χ²(1)=5,289 | p=0,021 | SAL-M vs CFA-M p=0,031 |
| EGR1-expressing nuclei | CgL | Two-way ANOVA | Sex | F(1,22)=0,020 | p=0,889 |  |
|  |  |  | Pain | F(1,22)=6,948 | p=0,015 |  |
|  |  |  | Sex*pain | F(1,22)=1,792 | p=0,194 |  |
| EGR1-expressing nuclei | PrL | Two-way ANOVA | Sex | F(1,22)=4,716 | p=0,041 |  |
|  |  |  | Pain | F(1,22)=5,799 | p=0,025 |  |
|  |  |  | Sex*pain | F(1,22)=2,120 | p=0,160 |  |
| EGR1-expressing nuclei | IL | Two-way ANOVA | Sex | F(1,24)=13,598 | p=0,001 |  |
|  |  |  | Pain | F(1,24)=0,032 | p=0,860 |  |
|  |  |  | Sex*pain | F(1,24)=0,137 | p=0,714 |  |
| Preference index (NOR) | n/a | Two-way ANOVA | Sex | F(1,28)=0,717 | p=0,404 |  |
|  |  |  | Pain | F(1,28)=0,968 | p=0,334 |  |
|  |  |  | Sex*pain | F(1,18)=0,474 | p=0,497 |  |
| Training Barnes Maze test | n/a | Repeated measures | Time | F(1,16)=16,090 | p<0,001 |  |
|  |  |  | Sex | F(1,16)=9,205 | p=0,008 |  |
|  |  |  | Pain | F(1,16)=0,077 | p=0,785 |  |
|  |  |  | Time*Pain | F(1,16)=4,234 | p=0,056 |  |
|  |  |  | Time*Sex | F(1,16)=12,812 | p=0,003 | M-session1 vs F-session1 p<0,001 |
|  |  |  | Time*Sex*pain | F(1,16)=0,124 | p=0,730 |  |
| Discrimination index (Barnes Maze test) | n/a | Two-way ANOVA | Sex | F(1,16)=3,294 | p=0,088 |  |
|  |  |  | Pain | F(1,16)=0,625 | p=0,441 |  |
|  |  |  | Sex*pain | F(1,16)=0,615 | p=0,444 |  |
| % time in target zone (Barnes Maze test) | n/a | Two-way ANOVA | Sex | F(1,16)=3,314 | p=0,087 |  |
|  |  |  | Pain | F(1,16)=0,613 | p=0,445 |  |
|  |  |  | Sex*pain | F(1,16)=0,631 | p=0,438 |  |
| Chance 50% (Barnes Maze test) | n/a | One-sample t-test (value 50) | SAL Male | t(4)=3.345 | p=0.029 |  |
|  |  |  | SAL Female | t(4)=2.893 | p=0.044 |  |
|  |  |  | CFA Male | t(4)=1.740 | p=0.157 |  |
|  |  |  | CFA Female | t(4)=0.065 | p=0.950 |  |
