## Supplementary figures and images for "Astrocytic remodeling and sex-dependent glutamatergic adaptations in the prefrontal cortex and nucleus accumbens in a preclinical model of persistent inflammatory pain"

### Figure S1.tif

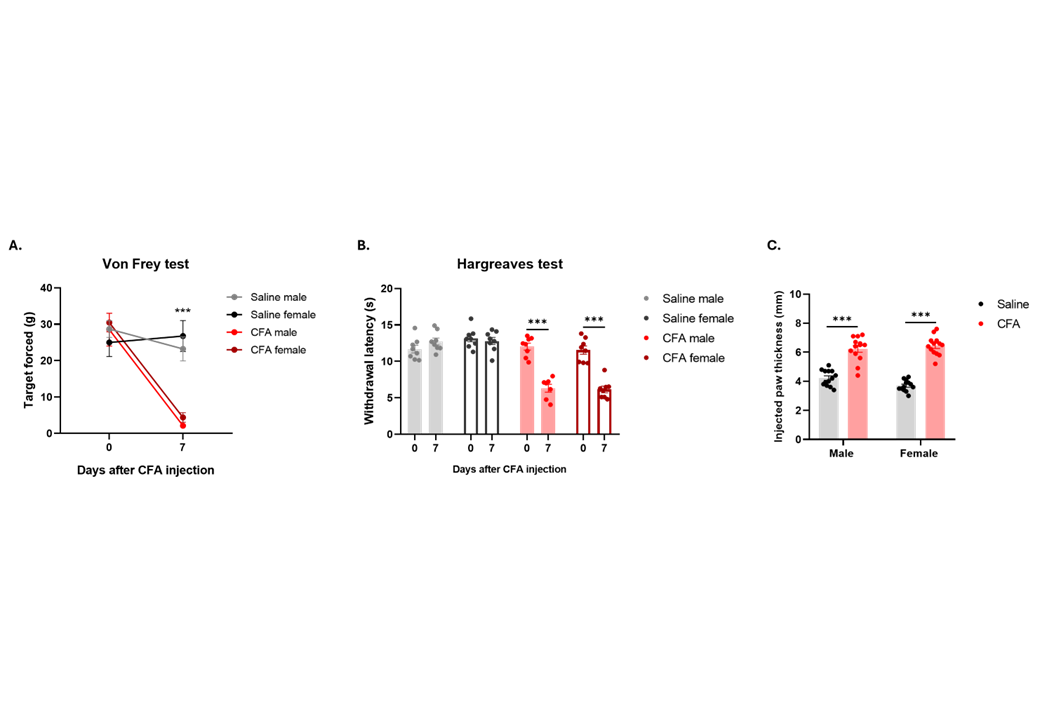

### Figure S2.tif

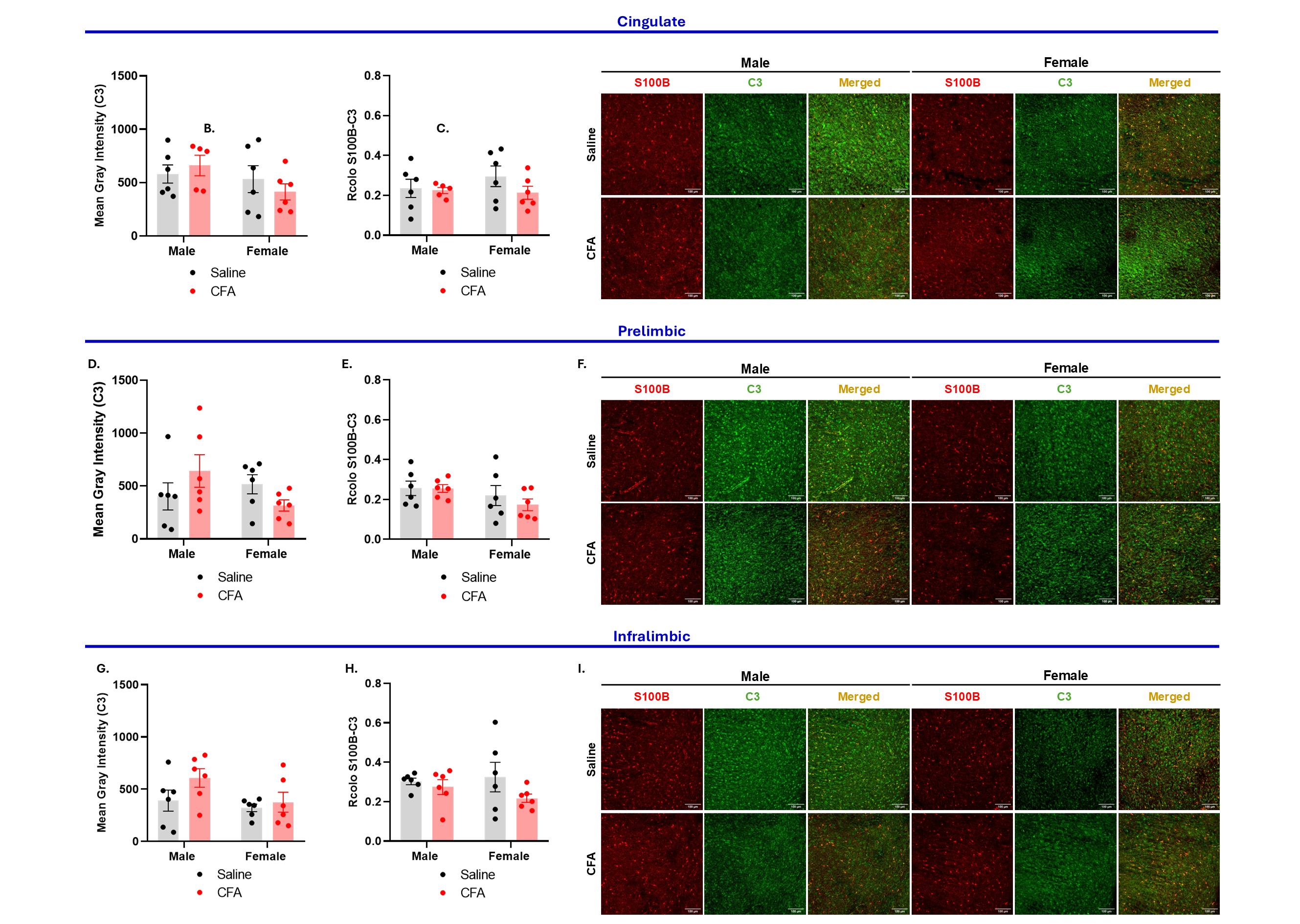

### Figure S3.tif

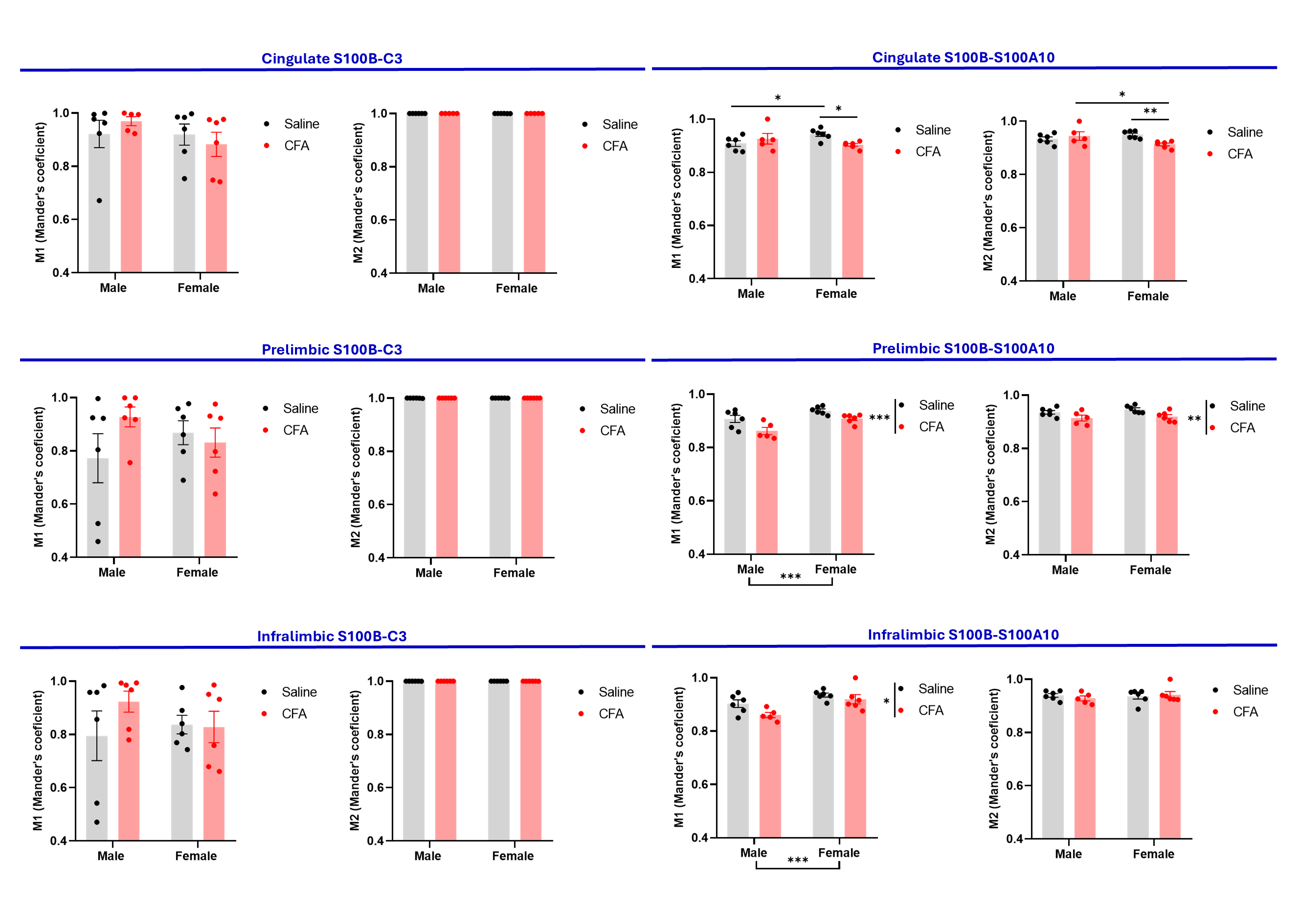
